# Slow ionic dynamics shape subthreshold oscillations and spike patterns in an ionic adaptive quadratic integrate-and-fire (iaQIF) neuron model

**DOI:** 10.64898/2026.12.24.776601

**Authors:** Hélène Soydemir, Mathieu Desroches, Damien Depannemaecker

## Abstract

Neuronal excitability is described by either biophysically detailed models, which are computationally costly, or phenomenological models, which often neglect slow ionic processes involved in excitability and pathological activity. We introduce the iaQIF model, a quadratic counterpart of an ionic adaptive exponential integrate-and-fire (AdEx) model. It couples membrane potential *V* to spike-triggered adaptation *w* and a slow variable *z* representing activity-dependent extracellular ionic dynamics. Except in fast bursting, *z* evolves four to ten times more slowly than adaptation. The threshold-and-reset mechanism makes the model a hybrid slow–fast system. Using phase-space analysis, geometric singular perturbation theory and numerical continuation, we show that the model reproduces a broad repertoire of firing patterns, including bursting, mixed-mode oscillations, irregular firing and sustained ictal-like activity. Without external input, slow ionic dynamics drive transitions between rest, subthreshold oscillations and firing. Subthreshold oscillations are associated with folded nodes of the reduced flow and saddle-focus equilibria of the full system. We derive the folded singularities in closed form and show that the relevant folded nodes lie near folded saddle-nodes of type II, which are associated with nearby singular Hopf bifurcations at finite time-scale separation. At the fast-bursting parameter set, the reduced flow instead has a folded saddle and a folded focus. Numerical rotation-count sectors show that the post-reset state predicts the number of subthreshold oscillations before the next spike. Repeated, alternating and irregular visits to these sectors accompany distinct interspike-interval patterns. Varying the slow variable’s target level *Z*_0_ produces asymmetric transitions between rest and activity, with coexistence of resting and firing states and increasing oscillation counts near the high-*Z*_0_ Hopf boundary. The precise termination of hybrid firing attractors remains unresolved. The iaQIF provides a minimal, analytically tractable framework linking subthreshold oscillations to folded singularities, singular Hopf dynamics and hybrid resets, while capturing slow-fast mechanisms of neuronal excitability.

## 1 Introduction

Model selection is driven by the scientific question at hand. Each level of description offers a different lens on the system, revealing certain aspects while inevitably leaving others unseen. Biophysical models describe physiological mechanisms explicitly, such as ionic currents [1] and, in later extensions, ion concentration dynamics and glial buffering [2–4]. In a cortical network model of this type, an increase in extracellular potassium, caused by intense firing or by blocked glial buffering, was sufficient to induce synchronous 2–3 Hz seizure-like bursting [5]. Slow potassium changes then modulated the burst frequency and, in some cases, led to faster oscillations at 10–15 Hz. Despite their mechanistic detail, such models are computationally demanding, limiting their applicability to large networks and long timescales [6, 7].

By contrast, phenomenological models offer computationally efficient descriptions of neuronal dynamics. Low-dimensional models have revealed key dynamical structures in single neurons [8–11]. Despite ongoing debate about their predictive power, reduced models can achieve substantial predictive accuracy: a two-variable adaptive model predicts 96% of the spike times of a detailed conductance-based neuron, while changing a single parameter, such as the reset voltage, can switch it between electrophysiological classes [12]. Such models thus provide a tractable framework for investigating how intrinsic neuronal properties shape activity. This is also the case at the scale of neuronal populations, through rate models of the Wilson–Cowan type [13], master equations [14], and exact mean-field reductions of quadratic integrate-and-fire networks [15, 16]. A complementary approach builds phenomenological models from observed activity. The Epileptor, for instance, captures the limit cycles and bifurcations underlying seizure onset and offset [17, 18].

Neurons operate on multiple time scales. In cortical neurons, adaptation ranges from milliseconds to tens of seconds [19–21], and models with only a few slow processes can reproduce this diversity [20]. Slow-fast models describe such dynamics by separating fast and slow variables [8,22], although this separation is not always clear-cut and may vary across phase space [23]. In reduced single-neuron models, a small number of slow variables can generate subthreshold oscillations and bursting [8, 24]. In other models, slow variables represent ion concentrations explicitly [2–4, 25].

The Adaptive Exponential Integrate-and-Fire (AdEx) model combines fast membrane dynamics with slower adaptation processes, providing a computationally efficient framework to reproduce a broad range of neuronal firing patterns [12, 26]. Its subthreshold dynamics and bifurcations, including subthreshold oscillations, have been characterized analytically [27]. The quadratic integrate-and-fire neuron (QIF), a canonical model of class 1 excitability, is almost as cheap to simulate as its linear counterpart, but as a one-dimensional model it can neither burst nor adapt [28]; with a recovery variable [29] or adaptation [30], it displays rich dynamics, including chaos. In such two-dimensional nonlinear integrate-and-fire models, bursting, spike adding and chaos can be understood through the adaptation map, which gives the value of the adaptation variable at each reset [31]. Mixed-mode oscillations arise there from the hybrid structure of the flow rather than from a separation of time scales [32], and canard cycles induced by the reset organize spike adding [33, 34].

In a conductance-based model, slow oscillations of ion concentrations generate seizure-like bursting, and the neuron enters depolarization block when extracellular potassium becomes sufficiently high [2]. Transitions between seizures, sustained ictal activity and depolarization block have also been described using a slow variable for extracellular potassium [4]. Such a variable gradually reshapes the bifurcation structure of the neuron [9] and lets excitability change over time without external input. A phenomenological ionic variable has also been introduced into the AdEx model, modulating both the resting potential and the spike threshold [35]. Slow potassium dynamics have also been added to the quadratic integrate-and-fire model [25, 36]. A canard has also been reported in a reduced single-neuron model with sodium and potassium dynamics [2].

Canards are trajectories of slow-fast systems that first follow an attracting slow manifold, pass near a fold, and then remain close to a repelling slow manifold for a substantial time. In systems with at least two slow variables, canards associated with folded singularities can generate the small oscillations of mixed-mode oscillations [37]. In neuroscience, canards have been studied in single-neuron models [38–40], in synaptically coupled neurons [41], and in classical and next-generation neural mass models [16,42–44]. In classical planar smooth slow-fast systems, canard explosions typically occur over exponentially narrow parameter ranges. With two slow variables, they arise robustly near folded singularities such as folded nodes [45, 46]. Folded-node canards underlie mixed-mode oscillations combining subthreshold oscillations and spikes in a conductance-based model of medial entorhinal stellate cells [47]. In integrate-and-fire models with reset, canards and mixed-mode oscillations have been analysed in planar models, with a single slow variable [31]. How folded nodes interact with the reset when a second slow variable is added has not been examined.

To our knowledge, however, the interaction between adaptation and a phenomenological ionic variable as two distinct dynamic slow variables in an integrate-and-fire model has not been systematically analysed. Their interaction can give rise to folded singularities, potentially leading to folded-node canards, mixed-mode oscillations (MMOs) and folded-node (FN) bursting oscillations [11]. Here, we introduce the ionic adaptive quadratic integrate-and-fire (iaQIF) model, a quadratic counterpart of the ionic AdEx model of [35], following the simplicity of Izhikevich’s formulation [48]. We investigate how the interplay between adaptation, slow ionic dynamics and the hybrid reset mechanism shapes neuronal activity, from subthreshold oscillations and spontaneous firing to bursting and ictal-like regimes. First, we separate two roles of the slow variable *z*. In some patterns, the spikes persist with *z* frozen, and *z* only selects and tunes the activity of the planar (*V, w*) subsystem, as in classical slow-wave bursting [8]. In others, the subthreshold oscillations disappear when *z* is frozen, because they require the motion of both slow variables *w* and *z*. Second, we show that these subthreshold oscillations occur in a region organized by a folded node near a folded saddle-node of type II [37, 45, 46, 49, 50]. We analyse how the reset, by setting the state after each spike or burst, changes the entry into this region and the subsequent oscillation count. Third, we examine how transitions between rest and activity change as the ionic target *Z*_0_ varies, including coexistence and growing oscillation counts near the offset region, an asymmetry reminiscent of seizure onset and offset [17,18]. This geometric picture also provides a basis for studying how noise could interact with subthreshold dynamics to generate noise-induced MMOs and FN bursting.

The model keeps the quadratic integrate-and-fire structure, for which exact mean-field reductions exist [15]. Mean-field models have also been derived for networks of Izhikevich neurons with adaptation, using a Lorentzian ansatz with moment closure [51], and this approach has been extended to conductance-based synapses with nonlinear NMDA currents [52] or models including neuromodulation [53, 54]. For a quadratic form of spike-frequency adaptation, the reduction is exact [55]. These results suggest that the planar (*V, w*) part of the iaQIF could be treated with similar methods. Including the ionic variable *z* would then link single-neuron slow-fast mechanisms to population dynamics.

The rest of the manuscript is organised as follows. In Section 2, we describe the model and its time-scale separation, derive the reduced and desingularized flows in fold-centred coordinates, classify the folded singularities, and distinguish FSN II from the full-system Hopf bifurcation. We introduce numerical rotation-count boundaries and the hybrid return map. In Section 3, we describe the six firing patterns, separate those reproduced by the planar subsystem from those that require the motion of *z*, and examine the geometry near the folded nodes and saddle-focus equilibria. Finally, in Section 4, we summarise the main results and propose perspectives for follow-up work.

## 2 Methods

### The iaQIF model

The model builds on the AdEx [12,26] and on its extension with a slow ionic variable [35]. To keep a non-linearity associated with the spike initiation [56], the exponential spike initiation is replaced by a quadratic form, as in the quadratic integrate-and-fire neuron [57]. The model couples the membrane potential *V* , the adaptation current *w* and a slow variable *z*:

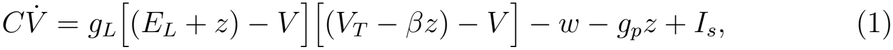

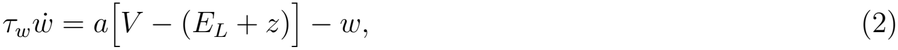

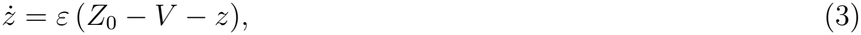

with the after-spike reset

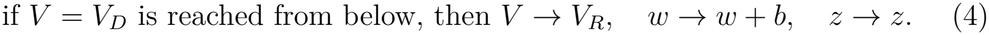

The variable *z* lumps together slow ionic fluctuations that change membrane excitability. It shifts the resting level *E*_*L*_ and the activation threshold *V*_*T*_. These two parameters reflect different processes: hyperpolarization for *E*_*L*_ and sodium channel activation for *V*_*T*_ , so *z* acts on *V*_*T*_ through a factor *β*. The term −*g*_*p*_*z* stands for the mechanisms that contribute to ionic homeostasis, such as Na^+^/K^+^ pumps, exchangers and co-transporters, with a global equivalent conductance *g*_*p*_. *Z*_0_ is the potential towards which the system is driven, and *ε* sets the rate of *z*. If *Z*_0_ deviates from its resting-state value, this may reflect an impaired physiological condition (e.g. accumulation of extracellular potassium). Because the voltage-dependent current is the product of two voltage differences, *g*_*L*_ is expressed in nS/mV. Near rest, the current is approximately linear, with a leak conductance *G* = *g*_*L*_Δ*V* , where Δ*V* = *V*_*T*_ − *E*_*L*_. The membrane time constant is therefore *τ*_*m*_ = *C/*(*g*_*L*_Δ*V* ) = 2-3 ms at *z* = 0. Parameter values are given in Table 1. No external input is applied (*I*_*s*_ = 0) and there is no refractory period.

**Table 1:** Parameter values for the six patterns. Patterns are grouped into two families that share *β* and *a*. Values in bold differ from the reference pattern of their family (FN bursting and irregular MMOs). *ν* = *ετ*_*w*_ is the ratio of the rates of *z* and *w*. In the ictal pattern, *Z*_0_ is switched from −47 to −45 mV. Common to all patterns: *g*_*L*_ = 1 nS mV^−1^, *E*_*L*_ = −65 mV, *V*_*T*_ = −55 mV, *I*_*s*_ = 0 pA, no refractory period.

|  | Burst family |  |  | Irregular family |  |  |
|  | FN bursting | Fast burst | Ictal | Paired | Alternating | Irregular |
|---|---|---|---|---|---|---|
| *C* [pF] | 30 | 30 | 30 | **20** | 30 | 30 |
| *β* | 0.1 | 0.1 | 0.1 | 0.2 | 0.2 | 0.2 |
| *a* [nS] | 2 | 2 | 2 | 8 | 8 | 8 |
| *τ<sub>w</sub>* [ms] | 100 | 100 | 100 | 100 | **250** | 100 |
| *b* [pA] | 14 | **10** | **5** | 20 | 20 | 20 |
| *ε* [ms<sup>−1</sup>] | 10<sup>−3</sup> | **10<sup>−2</sup>** | 10<sup>−3</sup> | 10<sup>−3</sup> | 10<sup>−3</sup> | 10<sup>−3</sup> |
| *ν* | 0.1 | **1** | 0.1 | 0.1 | **0.25** | 0.1 |
| *g<sub>p</sub>* [nS] | 0.001 | 0.001 | 0.001 | **0.01** | 0.001 | 0.001 |
| *V<sub>R</sub>* [mV] | −46 | −**50** | −**48** | −**65** | −60 | −60 |
| *V<sub>D</sub>* [mV] | −40 | −40 | −**30** | −30 | −30 | −30 |
| *Z*<sub>0</sub> [mV] | −42 | −42 | −**45** | −**29.98** | −30 | −30 |

### Slow-fast structure

To make the time-scale separation explicit, let Δ*V* = *V*_*T*_ − *E*_*L*_ *>* 0, *G* = *g*_*L*_Δ*V* , *J*_0_ = *G*Δ*V* = *g*_*L*_Δ*V* ^2^ and *τ*_*m*_ = *C/G*. For the parameters of Table 1, Δ*V* = 10 mV, *G* = 10 nS, *J*_0_ = 100 pA, and *τ*_*m*_ = 3 ms (2 ms for *C* = 20 pF). We use *τ*_*m*_ as a reference membrane time, not as the local relaxation time at every state. Indeed, the latter depends on the voltage derivative of the current and diverges at the fold of the critical manifold.

Introduce dimensionless variables

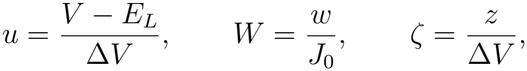

and the dimensionless parameters

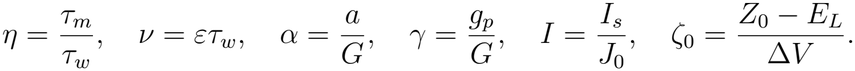

The three voltage differences in Eqs. (1)-(3) become *E*_*L*_ + *z* − *V* = Δ*V* (*ζ* − *u*), *V*_*T*_ − *βz* − *V* = Δ*V* (1 − *βζ* − *u*) and *Z*_0_ − *V* − *z* = Δ*V* (*ζ*_0_ − *u* − *ζ*). Substituting these identities and dividing by the appropriate scales gives, in the fast time *r* = *t/τ*_*m*_,

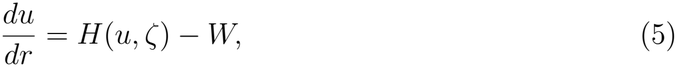

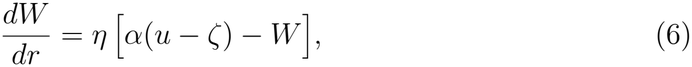

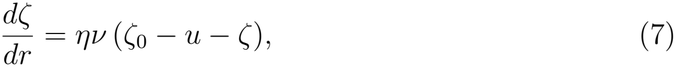

where

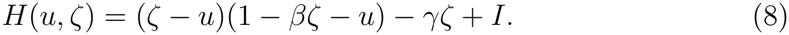

Equivalently, with the slow time *s* = *t/τ*_*w*_ = *ηr* and primes denoting *d/ds*, we obtain

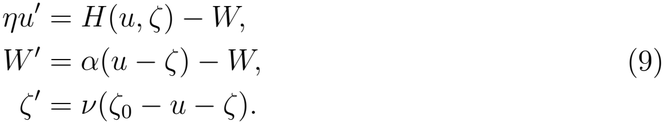

These equations are exactly equivalent to the original smooth equations; no approximation has yet been made. The reset at the first upward crossing of *u* = *u*_*D*_ is *u* → *u*_*R*_, *W* → *W* + *B, ζ* → *ζ*, where *u*_*R,D*_ = (*V*_*R,D*_ − *E*_*L*_)*/*Δ*V* and *B* = *b/J*_0_.

For all patterns, *η* ∈ [0.012, 0.03] and *ην* ≤ 0.03. Thus *u* is the fast variable and (*W, ζ*) are two slow variables in the smooth flow between resets. The ratio *ν* compares the nominal relaxation times of adaptation and *z*: *τ*_*z*_*/τ*_*w*_ = 1*/ν*, where *τ*_*z*_ = 1*/ε*. It equals 0.1 in four patterns, 0.25 in the alternating-spike pattern, and 1 in fast bursting. We take the singular limit *η* → 0 at fixed *ν >* 0, for instance by increasing *τ*_*w*_ and decreasing *ε* by the same factor. In particular, *ν* = 1 is compatible with a one-fast/two-slow system, whereas taking *ν* → 0 would introduce a separate time-scale limit. The spike-triggered changes of *W* need not be slow. We analyse the smooth flow between consecutive resets using geometric singular perturbation theory [58, 59].

The six parameter sets are prototypical examples chosen to illustrate each firing pattern. They were not fitted to biophysical measurements, and the rest of the parameter space remains to be explored.

### Critical manifold and fold

In the layer problem, obtained by setting *η* = 0 in Eqs. (5)-(7), *W* and *ζ* are frozen and the equilibria of the voltage equation form the critical manifold

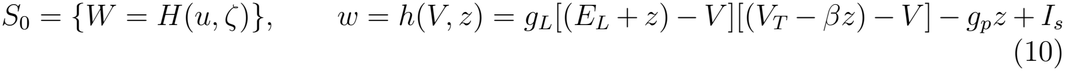

in dimensionless and dimensional coordinates, respectively. It is convenient to complete the square in *H*:

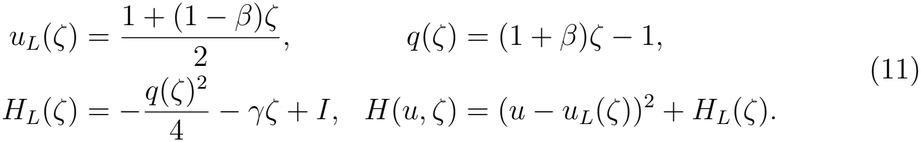

The layer eigenvalue is *H*_*u*_ = 2(*u* − *u*_*L*_), so *S*_0_ is attracting for 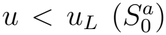 and repelling for 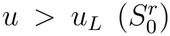. These sheets meet along the fold curve *L* = {*W* = *H*_*L*_, *u* = *u*_*L*_}, whose dimensional representation is

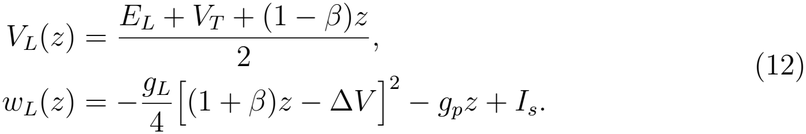

The fold is nondegenerate since *H*_*uu*_ = 2 and *∂*_*W*_ (*H* − *W* ) = −1 [60]. On compact normally hyperbolic subsets, away from the fold and resets, Fenichel theory yields locally invariant attracting and repelling slow manifolds 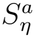 and 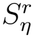 for sufficiently small *η >* 0. Not every trajectory of the layer problem converges to 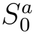; some reach the spike threshold. The geometry of *S*_0_ is independent of *Z*_0_, *a, τ*_*w*_, *ε, b, V*_*R*_ and *V*_*D*_ (Fig. 3).

**Figure 1.**
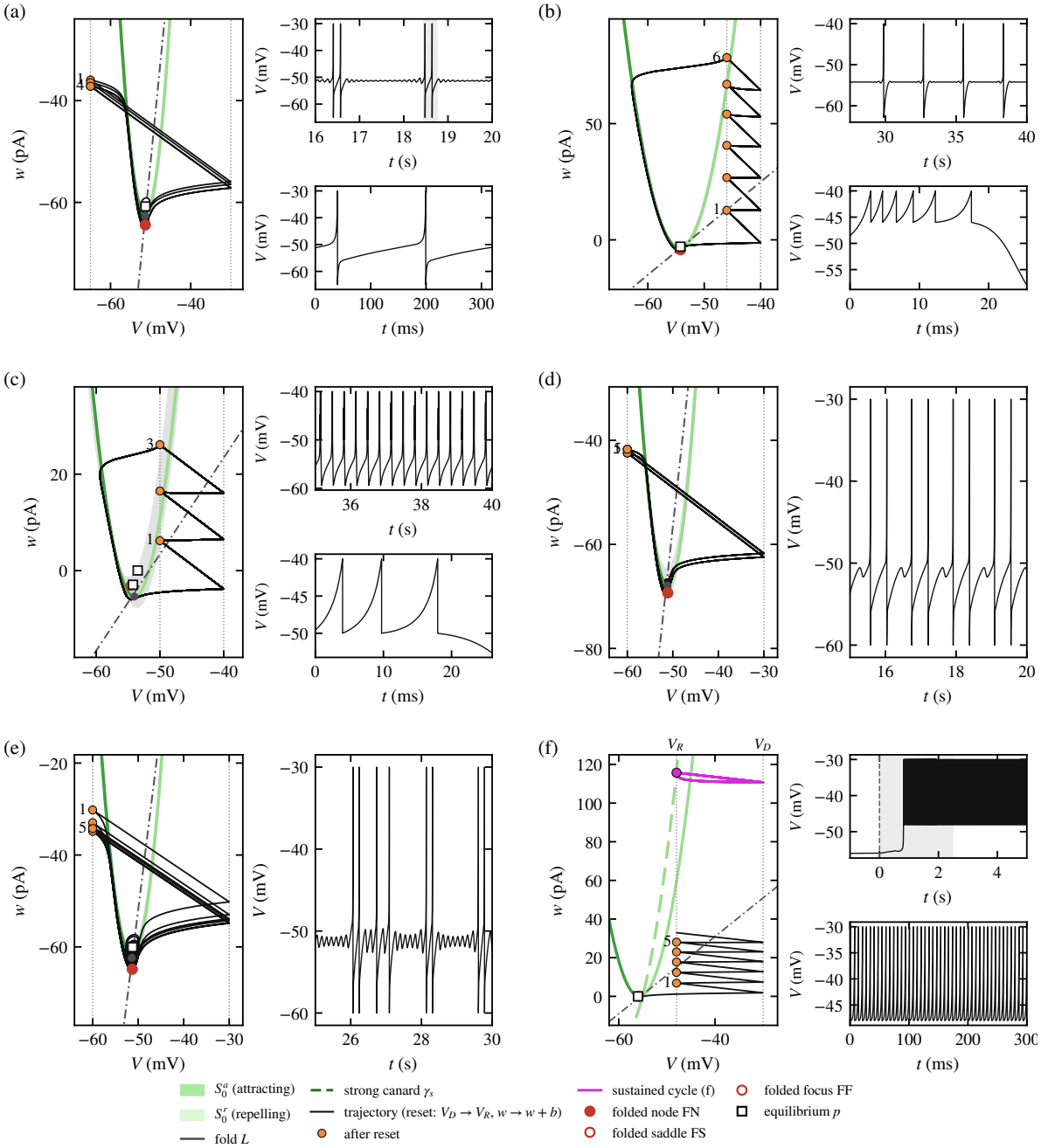
Six firing patterns of the iaQIF. (a) Paired spikes. (b) MMO bursting. (c) Fast bursting. (d) Alternating MMOs. (e) Irregular firing. (f) Ictal-like firing. Each panel shows the (*V, w*) phase plane (left) and *V* (*t*) (right). Red and blue curves are the attracting (*S*^*a*^) and repelling (*S*^*r*^) branches of the *V* -nullcline at the mean *z*. The black dot is the fold, and the grey band shows how the nullcline moves over the visited *z* range. The dash-dotted line is the *w*-nullcline. Dotted lines mark *V*_*R*_ and *V*_*D*_. Orange dots are resets, numbered in time order. Insets below (a-c) enlarge one spike pair or one burst, shown in green. In (f), *Z*_0_ is stepped from −47 to −45 mV at *t* = 0 (dashed line). The cross marks the initial rest state, and the magenta cycle is the sustained firing, whose last 300 ms are shown below. In (a-e), windows are taken at the end of 20-40 s simulations. No refractory period. Parameters are in Table 1.

**Figure 2.**
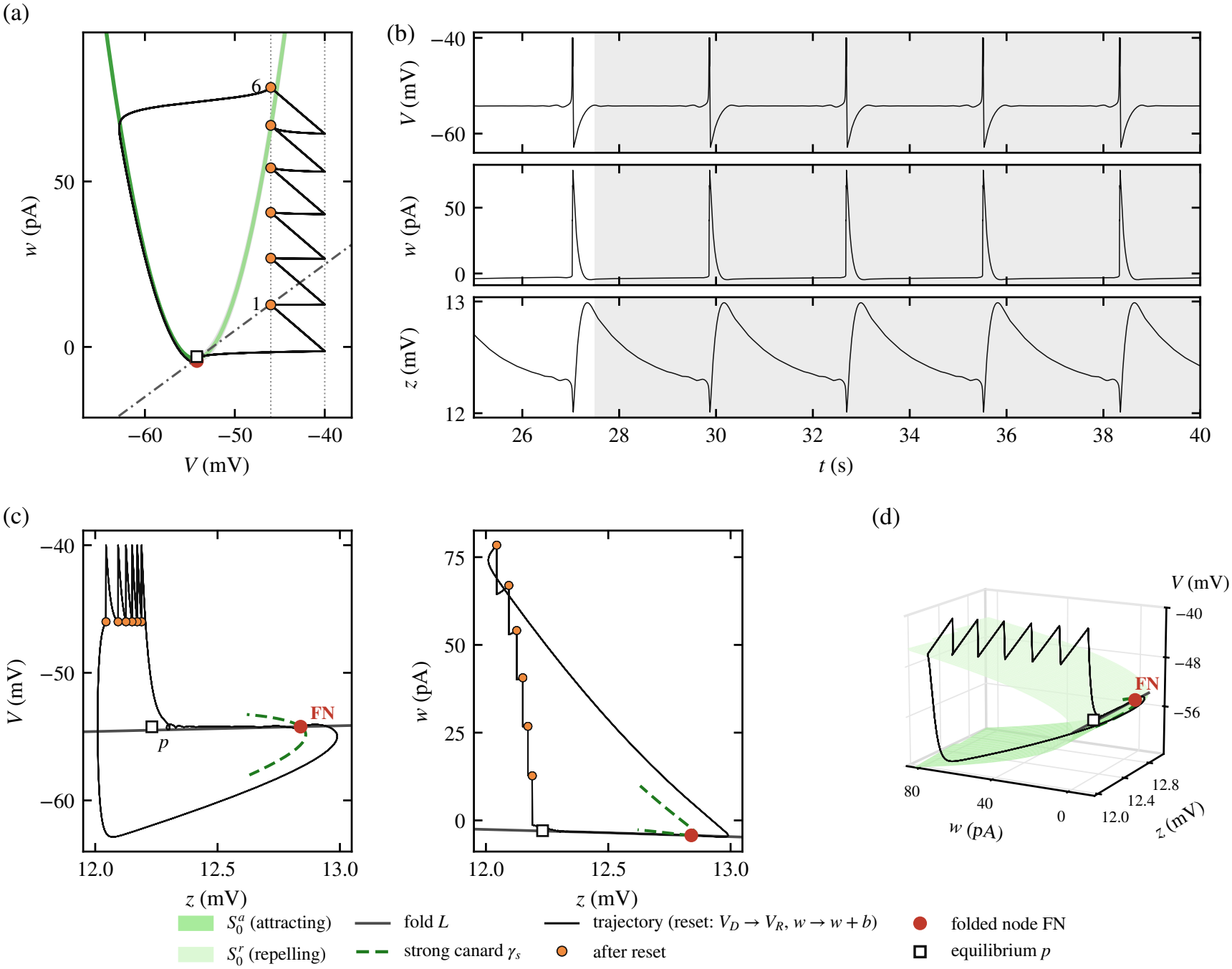
Bursts with MMOs near a folded node. (a) Phase plane (*V, w*). The *V* -nullcline is drawn at the mean value of *z*, with its attracting branch *S*^*a*^ in dark green, its repelling branch *S*^*r*^ in light green and the fold as a grey dot. The grey band shows the *V* -nullcline over the range of *z* in the window. The dash-dotted line is the *w*-nullcline, and the dotted vertical lines mark *V*_*R*_ and *V*_*D*_. The trajectory is in black. Each reset is drawn as a straight segment from (*V*_*D*_, *w*) to (*V*_*R*_, *w* + *b*), so that the increase of *w* appears as a saw-tooth. Orange dots are the six resets of one burst, numbered in time order. Red dot, folded node FN. Open square, equilibrium *p* of the full system. (b) Time courses of *V* , *w* and *z* over the last 15 s of a 40 s simulation. The grey area marks the window used in (a), (c) and (d), 27.5-40 s, over which *z* varies between 12.01 and 12.99 mV. (c) Projections onto (*z, V* ) and (*z, w*), with the fold *L* (grey) and the strong singular canard *γ*_*s*_ (dashed green). (d) Same trajectory in (*w, z, V* ) with the critical manifold (attracting sheet 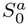 dark green, repelling sheet 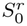 light green, fold *L* grey), as in Fig. 3. Bursts of six spikes recur every 2.82 s. Within a burst, interspike intervals grow from 1.7 to 5.2 ms, and the burst lasts 14.5 ms. *Z*_0_ = −42 mV, *V*_*R*_ = −46 mV, *b* = 14 pA, no refractory period.

**Figure 3.**
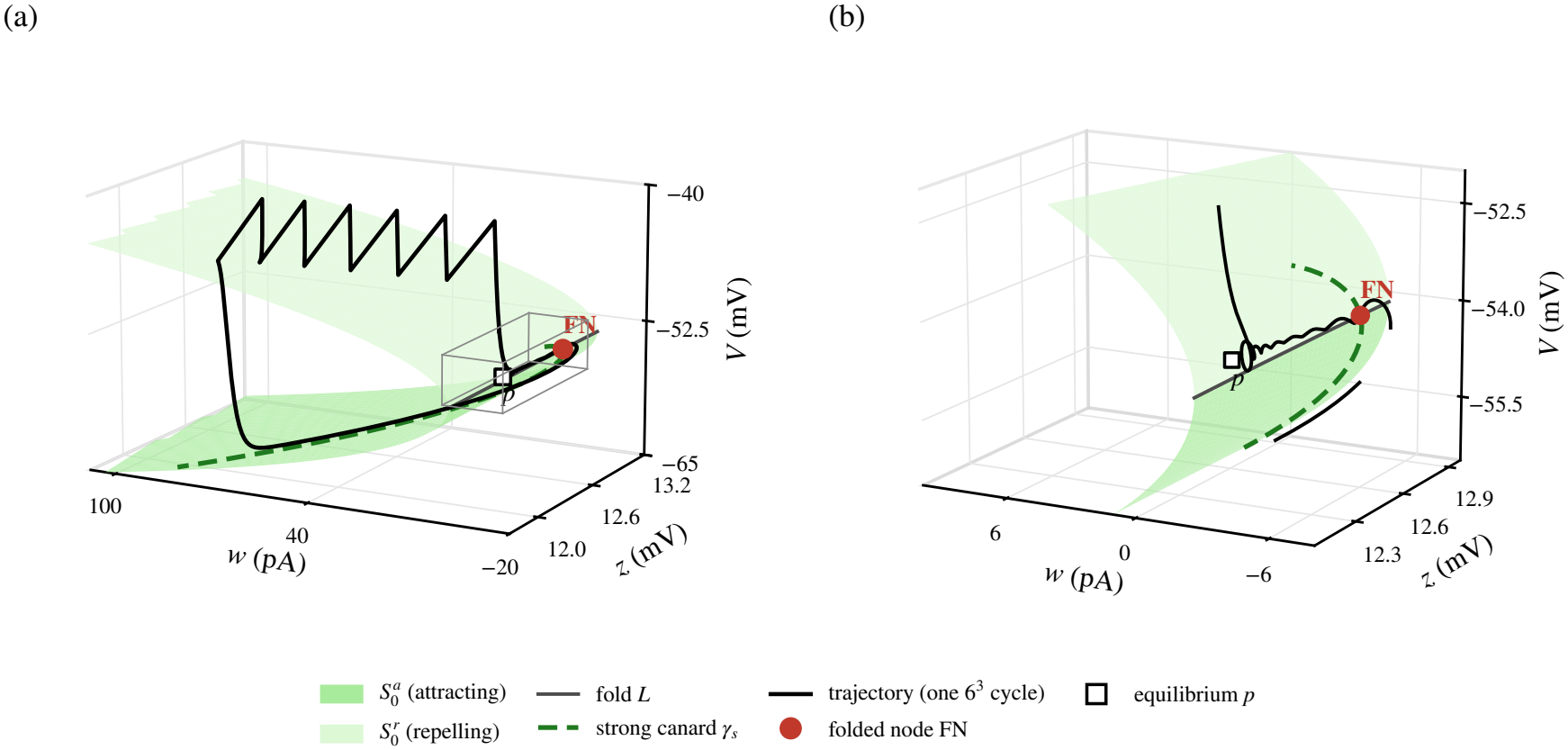
Near-fold geometry of the 6^8^ mixed-mode oscillation (Z_0_ = −42 mV). (a) Critical manifold *S*_0_ = *{w* = *h*(*V, z*)*}* in the (*w, z, V* ) space. Its attracting sheet 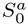 (dark green, *∂*_*V*_ *h <* 0) and repelling sheet 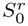 (light green) meet along the fold curve *L* = *{V* = *V*_*L*_(*z*)} (grey). Black, one cycle of the simulated trajectory. It consists of a burst of six spikes (saw-tooth, each reset sends *V* to *V*_*R*_ and increases *w* by *b*), a fast approach to 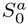, a slow drift on the attracting side inside the projected singular funnel bounded by the strong singular canard *γ*_*s*_ (dashed green), and small oscillations near the fold before the next burst. Red dot, folded node FN (*z* ≈ 12.84 mV, *V* ≈ −54.22 mV, eigenvalue ratio *µ* ≈ 0.034). Open square, equilibrium *p* of the full system, which lies on 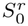 close to *L*. The grey box marks the region enlarged in (b). (b) Enlargement around FN showing the small oscillations between *p* and FN. Eight near-fold maxima occur (6^8^); three exceed 0.15 mV in amplitude (6^3^ with that amplitude threshold). The figure shows *S*_0_, not the finite-*η* slow manifolds. *V*_*R*_ = −46 mV, *b* = 14 pA, no refractory period.

**Figure 4.**
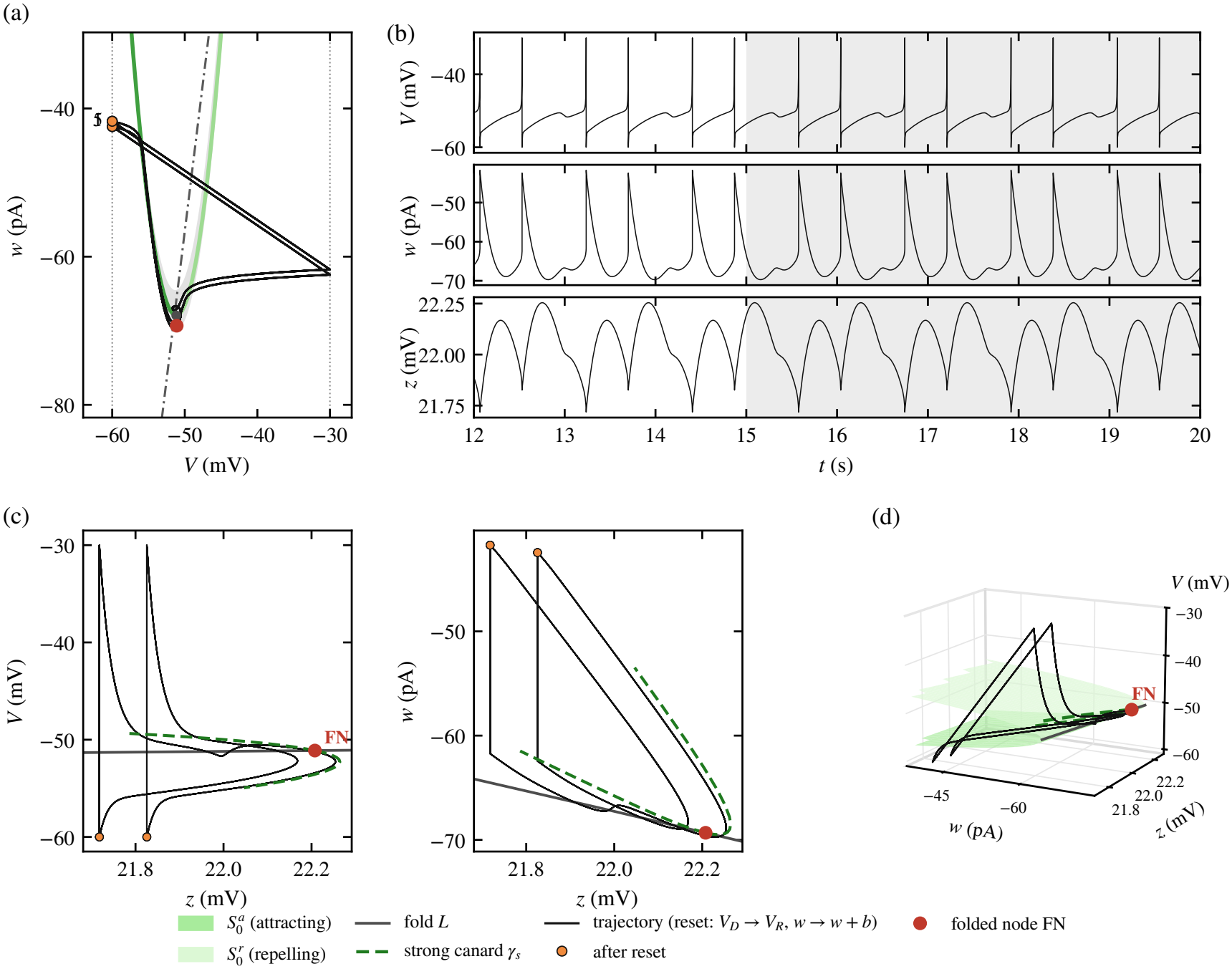
Alternating mixed-mode oscillations near a folded node. Same layout and conventions as Fig. 2. Window 15-20 s, over which *z* varies between 21.72 and 22.26 mV. Single spikes are separated by intervals of 0.46 and 0.70 s in alternation, and only the longer intervals contain a small oscillation, near the folded node FN (*z* = 22.21 mV). No equilibrium of the full system lies in the plotted window. *Z*_0_ = −30 mV, *V*_*R*_ = −60 mV, *b* = 20 pA, *τ*_*w*_ = 250 ms, no refractory period.

### Reduced and desingularized flows

Differentiating *W* = *H*(*u, ζ*) along the slow flow in Eq. (9) yields the reduced system on *S*_0_,

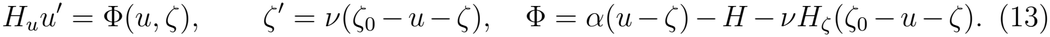

It is singular along *L*. Introducing the desingularized time *σ* through *ds/dσ* = −*H*_*u*_ preserves the time orientation on 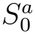 and reverses it on 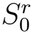. The desingularized system is [45, 46]

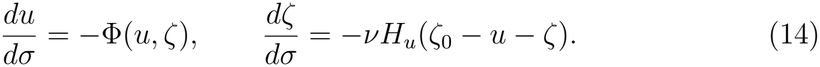

The quadratic voltage current also permits a particularly simple exact fold-centred representation. Set

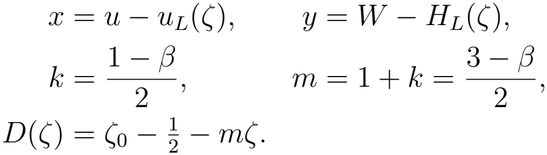

Let

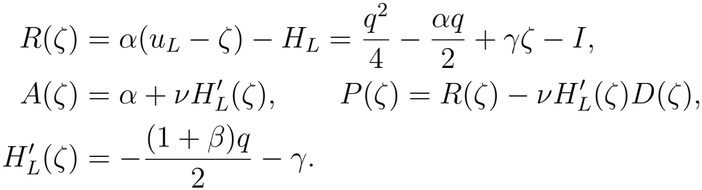

Here the prime on a function of *ζ* denotes its ordinary derivative. The full smooth equations in these coordinates, in slow time, are

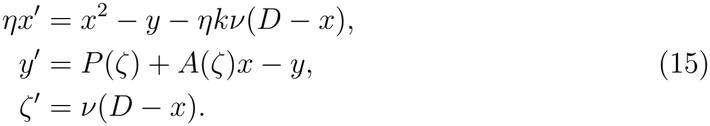

This change of variables is exact also for *η >* 0. The reset becomes *x*^+^ = *u*_*R*_ − *u*_*L*_(*ζ*^−^), *y*^+^ = *y*^−^ + *B, ζ*^+^ = *ζ*^−^. In these coordinates *S*_0_ = {*y* = *x*^2^}, with fold *x* = *y* = 0. Differentiating *y* = *x*^2^ gives 2*xx*^*′*^ = *P* + *Ax* − *x*^2^. Desingularizing by *ds/dσ* = −2*x* yields the equivalent planar system

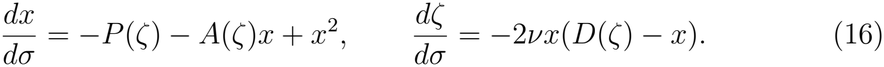

This form separates the polynomial determining the folded singularities from the local fold coordinate.

### Folded singularities and their classification

The folded singularities are the equilibria of Eq. (16) on *x* = 0, hence the zeros of

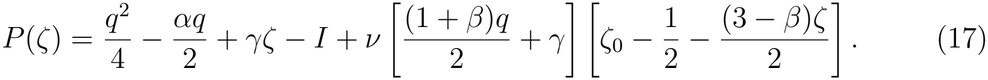

At a root *ζ*_*f*_ , the Jacobian in (*x, ζ*), its trace *T* and determinant *D* are

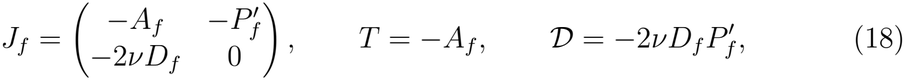

where the subscript *f* denotes evaluation at *ζ*_*f*_. For *D <* 0 the folded singularity is a folded saddle. If *D >* 0, it is a folded node for *T*^2^ *>* 4*D*, and a folded focus for *T* ^2^ *<* 4 *D*; *T <* 0 (respectively *T >* 0) corresponds to a stable (respectively an unstable) node in desingularized time. The equality *T* ^2^ = 4 *D >* 0 marks the repeated-eigenvalue boundary, while *T* = 0, *D >* 0 is a candidate Hopf point of the *desingularized reduced* vector field requiring further nondegeneracy tests. Neither is by itself a Hopf bifurcation of the full smooth system. For an incoming folded node with real *λ*_*s*_ *< λ*_*w*_ *<* 0, we define *µ* = *λ*_*w*_*/λ*_*s*_ ∈ (0, 1). A folded source does not have the same forward-time funnel on 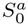. Only singularities which lie in the relevant subthreshold region and are accessible from the global return can organize the observed patterns.

Writing *P* = *p*_2_*ζ*^2^ + *p*_1_*ζ* + *p*_0_, with *c* = 1 + *β* and *d* = *ζ*_0_ − 1*/*2, gives

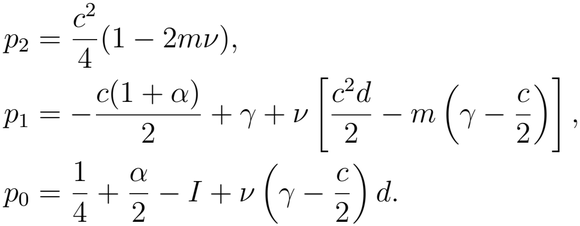

For *p*_2_ ≠ 0, the sign of 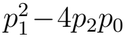 determines whether zero, one double or two distinct real folded singularities exist. If *p*_2_ = 0 and *p*_1_ ≠ 0, one solves the linear equation; if *p*_1_ = 0 as well, the constant term determines whether there are no roots or a continuum of roots.

### Folded saddle-nodes and singular bifurcation diagram

From Eq. (18), a zero eigenvalue occurs when 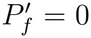 or *D*_*f*_ = 0. These conditions distinguish the two generic types of folded saddle-node [49, 50].

#### Folded saddle-node of type I (FSN I)

Two folded singularities can merge on the fold when *P* = *P* ^*′*^ = 0 and *D* ≠ 0 (a double root of *P* ). A generic FSN I requires also *P* ^*′′*^ ≠ 0, *T* ≠ 0 and a transverse parameter unfolding (e.g. *∂P/∂ζ*_0_ ≠ 0). Thus the curve along which the discriminant vanishes is a candidate FSN I locus, subject to these conditions.

#### Folded saddle-node of type II (FSN II)

An ordinary equilibrium of the full smooth system satisfies *x* = *D*(*ζ*), *y* = *x*^2^ and *R*(*ζ*) + *αx* − *x*^2^ = 0. It meets a folded singularity when *x* = 0, *D*(*ζ*_*f*_ ) = 0 and *R*(*ζ*_*f*_ ) = 0. Hence FSN II candidates satisfy

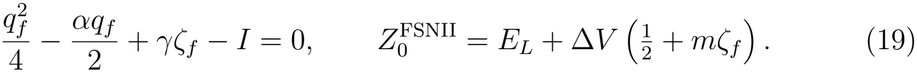

The two equilibrium branches then generically intersect transversely, with transcritical exchange in the desingularized reduced flow, not a saddle-node of the ordinary three-dimensional vector field. Sufficient genericity conditions here are 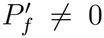, 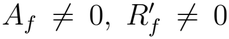 and 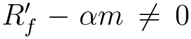; the derivatives of the folded and ordinary equilibrium conditions with respect to *ζ* are 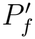 and 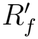, respectively. Along the folded branch, 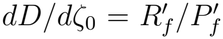, so the collision is transverse as *ζ*_0_ varies. We checked these nonzero conditions at both FSN II points for each parameter set in Table 1, at its actual *ν*. Degenerate intersections of the candidate loci require a separate analysis. The locations in Eq. (19) do not depend on *η* or *ν*.

The coefficient *p*_2_ vanishes for

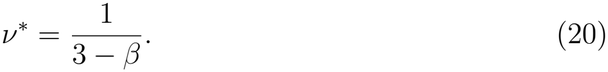

Generically one root remains finite and the other diverges when *ν* approaches *ν*^∗^. This is a degeneracy of the polynomial degree, not a universal bound on the existence of folded nodes: their classification depends on Eq. (18). For example, in the burst parameter family with *ν* = 1 and *Z*_0_ = −46.8 mV, there is an incoming folded node at *z* ≃ 9.0992 mV with *µ* ≃ 0.00340, although *ν*^∗^ = 1*/*2.9 ≃ 0.345. At the actual fast-bursting parameters (*Z*_0_ = −42 mV, *ν* = 1), the two folded singularities are a folded saddle and a folded focus (Table 2).

**Table 2:** Slow-fast quantities for the six patterns at the parameters of Table 1. FS: folded singularities, with *z* in mV, type and (for nodes) eigenvalue ratio *µ*. All the nodes and foci in the table are stable in desingularized time. The last column gives the nearest generic FSN II value of *Z*_0_ (mV) from Eq. (19).

| Pattern | *η* | *ν* | FS (*z*, type, *μ*) | *Z*<sub>0</sub> | *Z*<sub>0</sub><sup>FSNII</sup> |
|---|---|---|---|---|---|
| paired spikes | 0.020 | 0.1 | 8.36 node 0.373; 21.69 node 0.00490 | −29.98 | −29.73 |
| MMO bursting | 0.030 | 0.1 | 9.10 node 0.353; 12.84 node 0.0337 | −42 | −41.56 |
| fast bursting | 0.030 | 1 | 9.08 saddle; 12.26 focus | −42 | −41.56 |
| alternating | 0.012 | 0.25 | 8.34 node 0.452; 22.21 node 0.0285 | −30 | −29.67 |
| irregular | 0.030 | 0.1 | 8.34 node 0.379; 21.75 node 0.00647 | −30 | −29.67 |
| ictal | 0.030 | 0.1 | 9.10 node 0.109; 13.69 focus | −45 | −46.81 |

### Ordinary equilibria and Hopf bifurcations

At an ordinary equilibrium of the full smooth system,

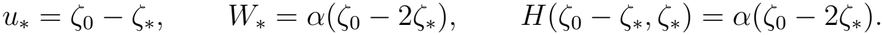

The last equation is quadratic in *ζ*_∗_. We retain equilibria below the spike threshold. The fast-time Jacobian is

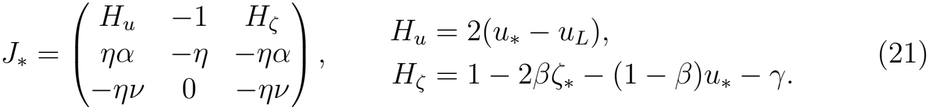

The physical-time eigenvalues are obtained by dividing the fast-time eigenvalues by *τ*_*m*_. Writing det(*λ* Id − *J*_∗_) = *λ*^3^ + *c*_1_*λ*^2^ + *c*_2_*λ* + *c*_3_, one has

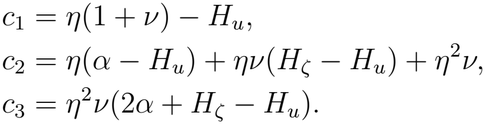

Stability requires *c*_1_, *c*_2_, *c*_3_ *>* 0 and *c*_1_*c*_2_ *> c*_3_. A Hopf candidate satisfies *c*_1_*c*_2_ = *c*_3_, *c*_2_ *>* 0 and *c*_1_ ≠ 0, with eigenvalues −*c*_1_ and 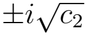. We locate the candidates along the equilibrium branches and check the crossing of the complex pair and the sign of the first Lyapunov coefficient [61] to determine the local Hopf criticality. In the frozen-*z* subsystem the 2 × 2 Jacobian instead has trace *H*_*u*_ − *η* and determinant *η*(*α* − *H*_*u*_), giving the planar Hopf condition *H*_*u*_ = *η* with *α > η* (and transverse crossing). In dimensional units this is *h*_*V*_ = *C/τ*_*w*_ *< a* and *V*_*H*_ − *V*_*L*_ = Δ*V η/*2. Frozen-subsystem Hopf bifurcations in *z* and full-system Hopf bifurcations in *Z*_0_ are distinct.

### Canards, rotation counts and proximity to FSN II

For a generic incoming folded node of the reduced flow, the singular strong canard *γ*_*s*_ and the fold bound a funnel in 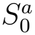. Trajectories in the funnel approach the folded node. At fixed 0 *< µ <* 1 and sufficiently small *η*, the singular strong and weak canards are associated with primary maximal canards, and secondary maximal canards arise under the usual nonresonance conditions [45,46]. The maximal canards are intersections of extensions of 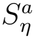 and 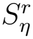; they organize sectors corresponding to different numbers of small rotations. In the classical folded-node regime, away from resonances, the formal number of secondary canards is *k*_sec_ = ⌊ (1 − *µ*)*/*(2*µ*) ⌋ [37,62]. Near FSN II, the distance of the ordinary equilibrium to the folded singularity becomes a second small parameter. At finite *η*, a nearby saddle-focus equilibrium and a singular Hopf bifurcation can organize oscillations in addition to the folded-node canards [37, 49, 50].

### Numerical rotation-count boundaries

We computed *γ*_*s*_ by backward integration of Eq. (14) from a small displacement along the strong eigenvector of the folded node. To explore rotation counts at finite *η*, we initialized the full smooth flow without resets at *V* − *V*_*L*_(*z*) = −6 mV with *w* = *h*(*V, z*) and varied *z*. We integrated to the first spike threshold and counted local maxima of *V* within 3 mV of the fold; for the comparison with the hybrid trajectories we recorded the first upward crossing of Σ = {*V* − *V*_*L*_(*z*) = −2 mV} and counted subsequent near-fold maxima before the next spike. We distinguish this mathematical count (all such maxima, with reset events excluded) from the number of oscillations exceeding a chosen amplitude threshold.

Changes of the count locate boundaries in a sampled family of initial conditions by bisection. We observed locally prolonged residence on the repelling side of *L* near these boundaries. The bisection tolerance of 10^−9^ mV and the change of less than 2 × 10^−6^ mV observed when the integration step is halved quantify the numerical accuracy, not the distance to a true invariant-manifold intersection. We call the computed intervals *rotation-count sectors* in this operational sense. A two-dimensional section has coordinates (*w, z*); using *z* alone assumes sufficiently strong contraction to the entrance curve. This should be checked when boundaries are close together.

We also tracked these boundaries in *Z*_0_ (steps of 0.02 mV) by shooting, and compared one of them with an orbit-segment boundary value problem in AUTO [63, 64]. The segment starts on 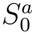 at *V* − *V*_*L*_ = −6 mV and ends on 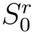 at *V* − *V*_*L*_ = +1 mV, with the integration time and *Z*_0_ free. The two procedures agreed within 10^−4^ mV on Σ. Both use endpoints on the critical manifold, however, rather than independently constructed slow manifolds; the exit offset of 1 mV is comparable to the inner fold scale 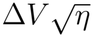. In parallel, we simulated the hybrid system with *Z*_0_ steps of 0.01 mV and compared the entry points after the final reset of a burst to the sector labels. A direct computation of both finite-*η* slow manifolds and of their intersections would be needed to identify the precise organizing geometry.

### Role of the reset

The local slow-fast vector field is independent of *b, V*_*R*_ and *V*_*D*_, while the global hybrid return depends on them. Immediately after a reset, let *w*^+^ = *w*^−^ + *b* and *z*^+^ = *z*^−^. The frozen layer has two distinct voltage equilibria only when *w*^+^ *> w*_*L*_(*z*):

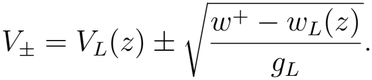

The lower root *V*_−_ is attracting and the upper root *V*_+_ is repelling. If *V*_*R*_ *< V*_+_ and the roots and trajectory lie in the relevant subthreshold layer domain, the leading-order landing point on 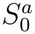 is

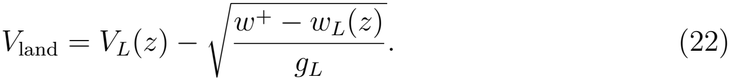

If *V*_*R*_ *> V*_+_, another spike may occur without a return to the attracting sheet; if *w*^+^ *< w*_*L*_(*z*), there is no layer equilibrium. The equality cases are degenerate for this landing approximation. During an *O*(1) fast-time segment the slow coordinates change by *O*(*η*) at fixed *ν*, but convergence to an *O*(*η*) neighbourhood of a normally hyperbolic sheet can require *O*( |log *η*| ) fast time. Near the fold or repeller, the frozen-layer estimate can be less accurate. We therefore determine the entry after a burst from the actual crossing of Σ, rather than only from Eq. (22).

We tested the numerical count prediction on hybrid simulations, varying *b* = 10-18 pA in the burst family while leaving the smooth vector field unchanged, and using the other parameter sets in Table 1. The numerical rotation-sector analysis used RK4 with Δ*t* = 0.002 ms (the main firing-pattern figures use the settings given in the Supporting Information). The net adaptation change across a burst of *n* spikes is 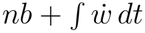, not exactly *nb*; the jump approximation is most accurate for bursts short relative to *τ*_*w*_.

A natural global description is the spike-to-spike return map. Let *X* = (*W, ζ*) denote a point on the post-reset plane *u* = *u*_*R*_ and *φ*_*r*_ be the smooth fast-time flow. If the first upward hit of *u*_*D*_ occurs at *T* (*X*), define

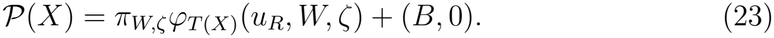

The map is two-dimensional and is only defined on states that return to threshold. A count function and the physical latency *τ*_*m*_*T* (*X*) can be associated with each such return. A burst can be described by an induced map from its final reset to that of the next burst. This separates the discrete reset-induced global return from the local smooth dynamics near the fold.

### Summary of singular quantities

The two FSN II locations (in mV) are −46.80616 and −41.56227 for the burst family, −48.33090 and −29.67299 for the irregular and alternating parameter sets, and −48.30895 and −29.72994 for paired spikes. The geometrical objects in this table are exact properties of the reduced flow. At the finite time-scale ratios of our model, we distinguish them from the independently computed ordinary equilibria and Hopf points of the smooth system and from the numerical return and rotation-count data.

## 3 Results

The planar aQIF model, with *V* and *w* only, has been characterised in detail [27, 48, 65]. We therefore focus on the dynamics added by the slow ionic variable *z*. We examine how *z* interacts with adaptation and the reset to shape the firing patterns, and which of these patterns require the motion of *z*. We first describe the repertoire, then the small oscillations near folded nodes and FSN II, and finally the transitions between rest and activity as *Z*_0_ varies.

### Dynamical repertoire

Three quantities organize the patterns. First, for fixed *z* the planar subsystem (*V, w*) has a Hopf bifurcation when *h*_*V*_ = *C/τ*_*w*_, provided *h*_*V*_ *< a* and the crossing is transverse. It lies on 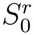, above the fold by Δ*V η/*2 (0.15 mV in the burst and irregular sets, 0.10 mV for paired spikes, and 0.06 mV for the alternating pattern). The first Lyapunov coefficients are positive for the planar Hopf points of these examples, consistent with subcritical Hopf bifurcations. For instance, their *z* values are 9.374 and 12.441 mV in the burst set, and 8.585 and 21.412 mV in the irregular set. Second, the interaction between *ν, Z*_0_ and the other slow parameters determines the character and position of the folded singularities (Eqs. (17) and (18)). All patterns except fast bursting have *ν* ≤ 0.25 (*ν* = 1); the absence of a folded node in the latter occurs at its particular parameter values, not for all *ν > ν*^∗^. Third, the slow drift 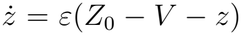 depends on the voltage. Near rest, *z* relaxes towards *Z*_0_ − *V*_rest_. During sustained firing, it moves towards *Z*_0_ − ⟨ *V* ⟩. In the burst and irregular sets, adaptation hyperpolarizes *V* after each burst or spike, and *z* rises. During the quiet phase near the fold, *z* then decreases slowly. In the ictal set, sustained firing raises ⟨ *V* ⟩ above rest and drives *z* down. Freezing *z* (*ε* = 0) helps to distinguish the patterns generated by the planar subsystem from those that require the motion of *z*. This separation is only a guide, because *z* moves by up to 1 mV during one cycle, and by 3 mV in fast bursting. In the burst set, freezing *z* leaves periodic bursts without small oscillations, and freezing *w* leaves tonic firing or rest. Both slow variables are therefore required for the small oscillations.

### MMOs near folded nodes and FSN II

In the next four patterns, small oscillations occur near the fold between spikes. The bursting MMO uses the burst parameter set. The other three patterns derive from the irregular parameter set. The paired-spike pattern differs by its capacitance, pump conductance, reset and ionic target (*C* = 20 pF, *g*_*p*_ = 0.01 nS, *V*_*R*_ = −65 mV, *Z*_0_ = −29.98 mV), and the alternating pattern by its slower adaptation (*τ*_*w*_ = 250 ms). In all four patterns, the reduced flow has a folded node near the region of small oscillations, with a small eigenvalue ratio (*µ* = 0.00490 to 0.0337). The global return after a reset moves the state into different numerical rotation-count sectors. These entry points may lie inside or outside the singular funnel. We describe the patterns with the MMO notation *L*^*s*^ for *L* consecutive spikes followed by *s* near-fold maxima, excluding reset instants; when using an amplitude threshold we state it explicitly.

#### Finite-time-scale geometry near the folded singularities

To assess the relevance of the classical folded-node limit at the actual parameters, we compute equilibria of the full smooth system and their eigenvalues using Eq. (21). In all four examples there is a saddle-focus equilibrium *p* on *S*_0_^*r*^, less than 0.3 mV above *L* (Table 3). Its complex pair has positive real part, and its real eigenvalue is negative. The four ratios 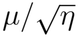 are 0.194 (FN bursting), 0.0346 (paired), 0.260 (alternating) and 0.0373 (irregular). These small ratios and the nearby equilibria suggest a regime influenced by FSN II and singular Hopf dynamics, in which a folded-node interpretation alone may be insufficient.

**Table 3:**
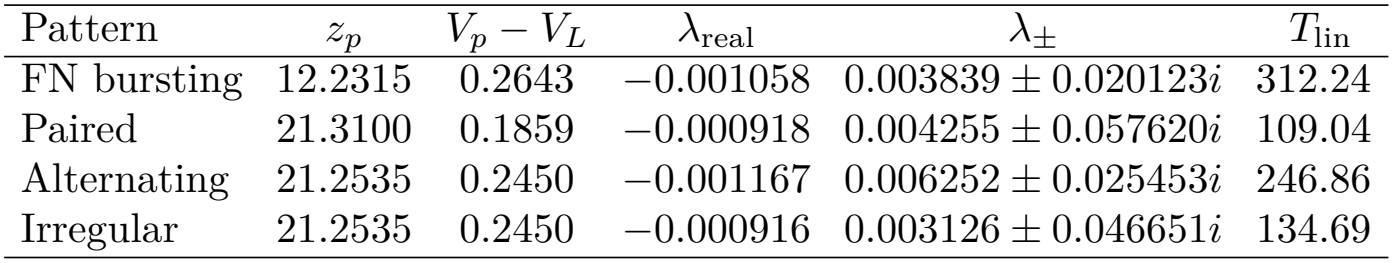
Ordinary near-fold equilibria of the full smooth system for the four MMO examples. The eigenvalues are expressed in ms^−1^ and *T*_lin_ = 2*π/*| Im *λ*_*±*_| in ms. The equilibrium positions (*z*_*p*_ and *V*_*p*_ − *V*_*L*_) are in mV.

| Pattern | *z<sub>p</sub>* | *V<sub>p</sub>* − *V<sub>L</sub>* | *λ*<sub>real</sub> | *λ*<sub>±</sub> | *T*<sub>lin</sub> |
|---|---|---|---|---|---|
| FN bursting | 12.2315 | 0.2643 | −0.001058 | 0.003839 ± 0.020123*i* | 312.24 |
| Paired | 21.3100 | 0.1859 | −0.000918 | 0.004255 ± 0.057620*i* | 109.04 |
| Alternating | 21.2535 | 0.2450 | −0.001167 | 0.006252 ± 0.025453*i* | 246.86 |
| Irregular | 21.2535 | 0.2450 | −0.000916 | 0.003126 ± 0.046651*i* | 134.69 |

**Table 4:** Parameter values explored in the grid search.

| **Parameter** | **Values** | **Unit** |
|---|---|---|
| *C* | 20, 30 | pF |
| *Z*<sub>0</sub> | −45, −42, −30, −20, −5 | mV |
| *τ<sub>w</sub>* | 100, 150, 250, 400 | ms |
| *ε* | 10<sup>−3</sup>, 10<sup>−2</sup> | ms<sup>−1</sup> |
| *β* | 0.1, 0.2, 0.5 | – |
| *a* | 1, 2, 8, 10 | nS |
| *V<sub>R</sub>* | −65, −62, −60, −48, −45 | mV |
| *V<sub>D</sub>* | −40, −30 | mV |

**Table 5:** Fixed parameters, initial conditions and numerical settings.

| **Parameter** | **Value** | **Setting** | **Value** |
|---|---|---|---|
| *g<sub>L</sub>* | 1 nS mV<sup>−1</sup> | Initial *V* | *E<sub>L</sub>* = −65 mV |
| *E<sub>L</sub>* | −65 mV | Initial *w* | 0 pA |
| *V<sub>T</sub>* | −55 mV | Initial *z* | 0 mV |
| *I<sub>s</sub>* | 0 pA | Refractory period | none |
|  |  | RK4 step (main figures) | 0.005 ms |
|  |  | RK4 step (sector scan) | 0.002 ms |
|  |  | Euler step (robustness check) | 0.1 ms |

The full-system Hopf locations are given in Table 6 (Supporting Information). In particular, increasing the time-scale separation at fixed *ν* moves the upper Hopf point towards the upper FSN II: 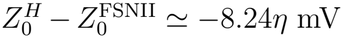 in the burst family and −6.73*η* mV in the irregular family, while the dimensionless angular frequency *ω*_*H*_ scales as 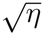 (Table 7). This numerical scaling is consistent with a singular Hopf bifurcation [49, 50]. It does not identify a hybrid cycle termination, and does not by itself determine whether the small oscillations are controlled by slow-manifold intersections, the saddle-focus, or both. To study a joint FSN II limit, one would vary *Z*_0_ towards the FSN II value together with *η*, rather than just decreasing *η* at a fixed *µ*.

**Table 6:** Hopf points of the full smooth system. Both *Z*_0_ values are in mV, periods are in ms, and the final two columns give signs of the corresponding normal-form first Lyapunov coefficients. Burst and ictal-like examples share the same smooth vector field for a given *Z*_0_.

| Family | *Z*<sub>0,−</sub><sup>*H*</sup> | *Z*<sub>0,+</sub><sup>*H*</sup> | *T*<sub>−</sub> | *T*<sub>+</sub> | *l*<sub>1,−</sub> | *l*<sub>1,+</sub> |
|---|---|---|---|---|---|---|
| Burst / ictal-like | −46.31434 | −41.80940 | 263.47 | 282.42 | + | + |
| Fast burst | −46.70860 | −41.30917 | 235.61 | 414.76 | + | + |
| Paired | −48.00799 | −29.86555 | 100.60 | 107.41 | + | + |
| Alternating | −48.18103 | −29.75007 | 193.66 | 232.19 | + | + |
| Irregular | −47.88105 | −29.87489 | 123.97 | 132.53 | + | + |

**Table 7:** Scaling at the upper Hopf point as *η* decreases at fixed *ν* (0.1 in both families). Here 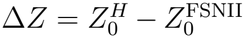 in mV, and *ω*_*H*_ denotes angular frequency in dimensionless fast time *r* = *t/τ*_*m*_. The FSN II values are −41.562270 and −29.672987 mV, respectively. The stabilization of the ratios is consistent with a singular Hopf scaling, not a proof of the normal-form hypotheses.

|  | Burst family |  | Irregular family |  |
| *η* | Δ*Z*/*η* | *ω<sub>H</sub>*/√*η* | Δ*Z*/*η* | *ω<sub>H</sub>*/√*η* |
|---|---|---|---|---|
| 0.030000 | -8.23757 | 0.38534 | -6.73006 | 0.82118 |
| 0.015000 | -8.24035 | 0.40405 | -6.73136 | 0.83017 |
| 0.007500 | -8.24150 | 0.41310 | -6.73198 | 0.83463 |
| 0.003750 | -8.24203 | 0.41756 | -6.73229 | 0.83685 |
| 0.001875 | -8.24228 | 0.41977 | -6.73245 | 0.83795 |

### Folded-node bursting

The neuron fires bursts of six spikes separated by 2.8 s of quiescence. Within a burst, the interspike intervals grow from 1.7 to 5.2 ms. The spikes occur at *z* between 12.04 and 12.19 mV. With *z* frozen in this range, the planar subsystem with reset also fires six-spike bursts; the interburst gaps are much shorter (approximately 0.40-0.41 s in the independent frozen-*z* integrations). Thus the active phase can be reproduced by the planar subsystem, whereas the long silent-phase MMO depends on the motion of both slow variables. After the burst, *z* rises to 12.99 mV and the trajectory approaches 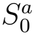, entering the numerical sector of eight rotations near the folded node at *z* = 12.84 mV (*µ* = 0.0337). It makes eight near-fold maxima in every cycle, giving 6^8^ in our mathematical counting convention. Three of these exceed 0.15 mV in amplitude in the illustrated cycle (6^3^ in the amplitude-filtered convention). The trajectory leaves the fold at *z* ≈ 12.20 mV, starting the next burst.

#### Geometry of the FN bursting oscillations

After each burst, the final reset initiates a fast approach to the attracting sheet, as described by Eq. (22). We measure the signed displacement *δ* from the singular strong canard in the projected entrance section, positive on the funnel side. At *Z*_0_ = −42 mV the estimated landing point is on the funnel side (*δ* = +0.23 mV, Fig. 3). The subsequent trajectory rotates in the neighbourhood of both the folded node and the saddle-focus equilibrium *p*. This is consistent with the classical folded-node slow geometry [46,66], but at the finite value of *η* the contribution of the nearby singular Hopf dynamics must also be considered.

The independently generated rotation-count scan from the smooth flow gives a staircase of counts before the next spike (Fig. 13). For instance, the hybrid trajectory crosses Σ after the final reset at *z* = 12.944591 mV, *w* = −1.062346 pA and subsequently makes eight near-fold maxima. The nearest sampled smooth-flow crossing, at *z* = 12.943923 mV and *w* = −1.060845 pA, also predicts eight. This comparison supports the dependence on the entrance state. It does not, however, establish that each boundary of the staircase is an intersection of 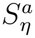 and 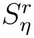.

### Alternating MMOs

With slower adaptation (*τ*_*w*_ = 250 ms), the neuron fires single spikes at intervals that alternate between 0.46 and 0.71 s. The longer intervals contain one small oscillation, giving the periodic sequence 1^1^ 1^0^. For frozen *z* in the tested range [21.7, 22.3] mV, the lower planar equilibrium is stable and nearby trajectories converge to rest. No equilibrium of the *full* system lies in that plotted *z* interval (the nearby full-system saddle-focus is at *z* = 21.2535 mV). Thus the frozen-*z* equilibrium must not be confused with that of the three-dimensional flow. The observed spike release involves slow drift. The reduced flow has a folded node at *z* = 22.21 mV with *µ* = 0.0285. The post-reset entry points lie just outside the singular funnel and fall within the numerical sectors of one and zero rotations, respectively.

During the longer intervals, the trajectory spends about 136 ms on the repelling side of the fold, 45 times the reference membrane time scale *τ*_*m*_ = 3 ms, staying within 0.63 mV of *L* before returning below it. In the shorter intervals it spends about 150 ms above the fold before the spike. When the time scales of both slow variables are increased by a factor *f* at fixed *ν*, the number of small oscillations per interval rises from 0-1 at *f* = 1 to 2-3 at *f* = 8, the time above the fold increases from 136 to 360 ms, and the maximum distance above it falls from 0.63 to 0.17 mV, approximately as *f* ^−0.6^. The latter trend is consistent with motion in a shrinking fold neighbourhood. These are signatures of slow-fast dynamics, but changing *η* also changes the global return; proximity to 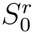 does not prove that the trajectory follows a finite-*η* maximal canard.

### Paired spikes

The neuron fires pairs of spikes 158-163 ms apart, separated by 1.6-1.9 s of quiescence. The quiescent phases contain 13 to 16 small oscillations, and each additional oscillation lengthens the phase by about 0.1 s. The pattern is thus an MMO built from 2^13^-2^16^ blocks, with 15 and 16 oscillations in 96% of the phases. No fixed period was observed in the sampled blocks, and the sequence changes when the time step is halved while the distribution of counts is preserved. The trajectory stays near a folded node at *z* = 21.69 mV with *µ* = 0.005. The first reset of a pair lands in the sector of zero rotations, and the second spike follows after 160 ms. The second reset lands in a sector of 13 to 16 rotations. The operational sectors are narrow, with a reported median width of 0.011 mV on the sampled entrance curve, and successive entry points fall in different sectors. The narrow widths mean that nearby sampled entry points can give different oscillation counts; these are numerical measurements, not consequences of the classical asymptotic count alone. The number of oscillations therefore stays within a narrow range but varies from one phase to the next.

### Irregular MMOs

Varying *Z*_0_ within the MMO regime can lead to periodic or irregular firing (see Fig. 12). At *Z*_0_ = −30 mV, the neuron fires single spikes and pairs. The two spikes of a pair are 168-211 ms apart. The quiet phases contain 1 to 12 small oscillations and last 0.36 to 1.82 s, each oscillation adding about 0.13 s. The post-reset entry points lie outside the singular funnel and visit twelve operational rotation-count sectors during the sampled trajectory. The number of small oscillations can be predicted from the entry sector in the tested quiet phases. Unlike the bursting MMO, which repeatedly enters the same sector, and the alternating MMO, which alternates between two sectors, the irregular example samples a wider range of rotation counts. The variation in the duration of the quiet phases reflects this diversity of entry states.

### Patterns without subthreshold oscillations

In the last two patterns, the spiking persists with *z* frozen, as in two-dimensional adaptive integrate-and-fire models [27, 31]. The variable *z* selects and tunes these patterns, but does not generate the spikes. No small oscillations occur, for two different reasons. For the fast-bursting parameter set, the reduced flow has no folded node. In the ictal-like pattern, a folded node exists, but the trajectory leaves the fold for sustained firing and never returns to it.

#### Fast bursting

With *ε* = 10^−2^ ms^−1^, *z* evolves on the same time scale as *w* (*τ*_*z*_ = *τ*_*w*_ = 100 ms). Both remain slow compared with *V*. The neuron fires bursts of three spikes (intraburst intervals 5.7 and 8.2 ms) every 334 ms. With *z* frozen at the lower end of its range, the planar subsystem produces similar bursts of two to three spikes, which therefore arise from the hybrid mechanism of planar integrate-and-fire models [26, 31]. At the upper end, the tested planar trajectory stays at rest. At these parameter values, *ν* = 1 and *Z*_0_ = −42 mV, the folded singularities given by Eqs. (17)-(18) are a saddle at *z* = 9.0833 mV and a focus at *z* = 12.2557 mV. The fold therefore carries a folded focus in the range of *z* visited and a folded saddle outside it, and no subthreshold oscillations occur.

#### Sustained ictal spiking

In this pattern, the spiking is again planar, but its onset requires the motion of *z*. After a silent phase, the neuron switches to sustained firing at 150 Hz with a regular rhythm (coefficient of variation (CV) of the interspike intervals below 10^−3^ in the sustained state). During the silent phase, *z* rises from 9.0 mV towards *Z*_0_ − *V*_rest_ = 11 mV, with *V*_rest_ = −56 mV, and brings the planar subsystem into its spiking range. Firing then drives *z* down to *Z*_0_ − ⟨ *V*⟩ ≈ 0.54 mV, a value at which the planar subsystem started from rest stays silent. Started from the state reached on the trajectory, it keeps firing at the same rate. The planar subsystem is therefore bistable, and the spiking cycle and the rest state coexist. The slow variable triggers the transition, and bistability makes it self-sustained.

## 4 Discussion

The iaQIF adds a slow ionic variable *z* to the adaptive QIF. It produces bursting, paired spikes, mixed-mode oscillations, irregular firing and sustained ictal-like firing without any external input current in the *V* equation. In integrate-and-fire models such as the AdEx, the firing pattern is usually selected by an injected current [26]. Here the patterns are set by *Z*_0_, the potential towards which *z* is driven. A deviation of *Z*_0_ from its resting value can be read as a level of ionic impairment, such as the accumulation of extracellular potassium. Unlike a current, *Z*_0_ acts through *z* on both the effective rest and the threshold, and on the slow time scale 1*/ε*. The local folded singularities depend on *Z*_0_ and the smooth-flow parameters, but not on *b* or *V*_*R*_. Changing the reset can alter the number of spikes per burst and the entrance into the region of subthreshold oscillations without changing the continuous slow-fast vector field.

In planar slow-fast models, maximal canards can act as thresholds, and a perturbation applied near one can determine whether a small oscillation occurs [67]. With two slow variables, classical folded-node dynamics organize a family of maximal canards and rotation sectors. In the present system, the reset changes where the trajectory enters the near-fold region. The sampled rotation-count sectors link variations of the entry state to variations in oscillation count, and hence to changes in the time spent near the fold. Further computations are needed to identify the geometrical objects bounding the finite-parameter sectors. This suggests that weak synaptic inputs or noise arriving during the quiet phase could change the number of subthreshold oscillations and thus the timing of the next spike. In networks, coupling acts as a time-dependent effective parameter, suggesting that iaQIF networks could display related collective effects.

In the bursting pattern, the spikes of the burst can be generated by the planar hybrid subsystem with frozen *z*, while the long silent phase passes near a folded node and its nearby saddle-focus equilibrium. The pattern is thus related to folded-node bursters whose small oscillations occur in the silent phase [11], with an additional finite-parameter FSN II/singular-Hopf contribution to be resolved.

With two slow variables, canards of a generic folded node are robust under appropriate conditions [46]. However, in all four sets with subthreshold oscillations, a saddle-focus equilibrium lies on the repelling critical sheet less than 0.3 mV from the fold, and *µ* is small compared with 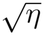. The FSN II and nearby singular Hopf bifurcations are therefore central to the finite-*η* interpretation [37, 49, 50]. For example, the irregular set has a linear oscillation period at the equilibrium of 134.69 ms, close to the observed 138 ms (Table 3). The agreement supports a role for the nearby equilibrium but does not exclude canard-induced rotation sectors.

Two complementary ingredients may therefore organize MMO bursting: a reset-dependent global return, which controls burst termination and entry into a local near-fold region, and a continuous slow-fast oscillation mechanism. The frozen-layer condition *V*_*R*_ *< V*_+_ in the presence of two voltage roots clarifies when the reset sends the trajectory towards the attracting sheet. Near a repelling root, the delay can become large; reset-induced canard cycles have previously been studied in adaptive integrate-and-fire models [33, 34]. In iaQIF this mechanism may interact with the local folded-node and singular-Hopf geometry. The burst changes adaptation by 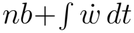, which determines the post-burst state together with the change in *z*. The spike-to-spike map (23) formalizes this coupling: successive returns can repeatedly visit one sector, alternate between sectors, or visit a broader set of sectors, producing different oscillation counts and interspike intervals.

Planar integrate-and-fire models can produce MMOs without time-scale separation [31, 32]. There, invariant manifolds of the smooth flow and the reset can partition a one-dimensional reset line into intervals with different oscillation counts. The iaQIF has a two-dimensional reset section and a continuous near-fold geometry including folded singularities and saddle-focus equilibria. In the potassium QIF [36], bursting and depolarization block come from slow passage through bifurcations of a one-dimensional fast subsystem. In the present iaQIF examples, the second moving slow variable introduces folded singularities and makes the additional silent-phase oscillations possible. In Hindmarsh-Rose and map-based models, irregular bursting also comes from the interaction between fast and slow variables [68, 69]. The iaQIF adds the reset. It moves the entry point from one rotation sector to another, which changes the number of small oscillations and the next interspike interval.

The paired spikes of the iaQIF are about 160 ms apart and followed by subthreshold oscillations (Fig. 5). They differ from the doublets of lateral amygdala neurons, whose spikes are a few milliseconds apart [70], and resemble the MMOs of entorhinal stellate cells [47]. Folded-node MMOs also exist in piecewise-linear systems [71], so the mechanism does not depend on the smoothness of the nonlinearity.

**Figure 5.**
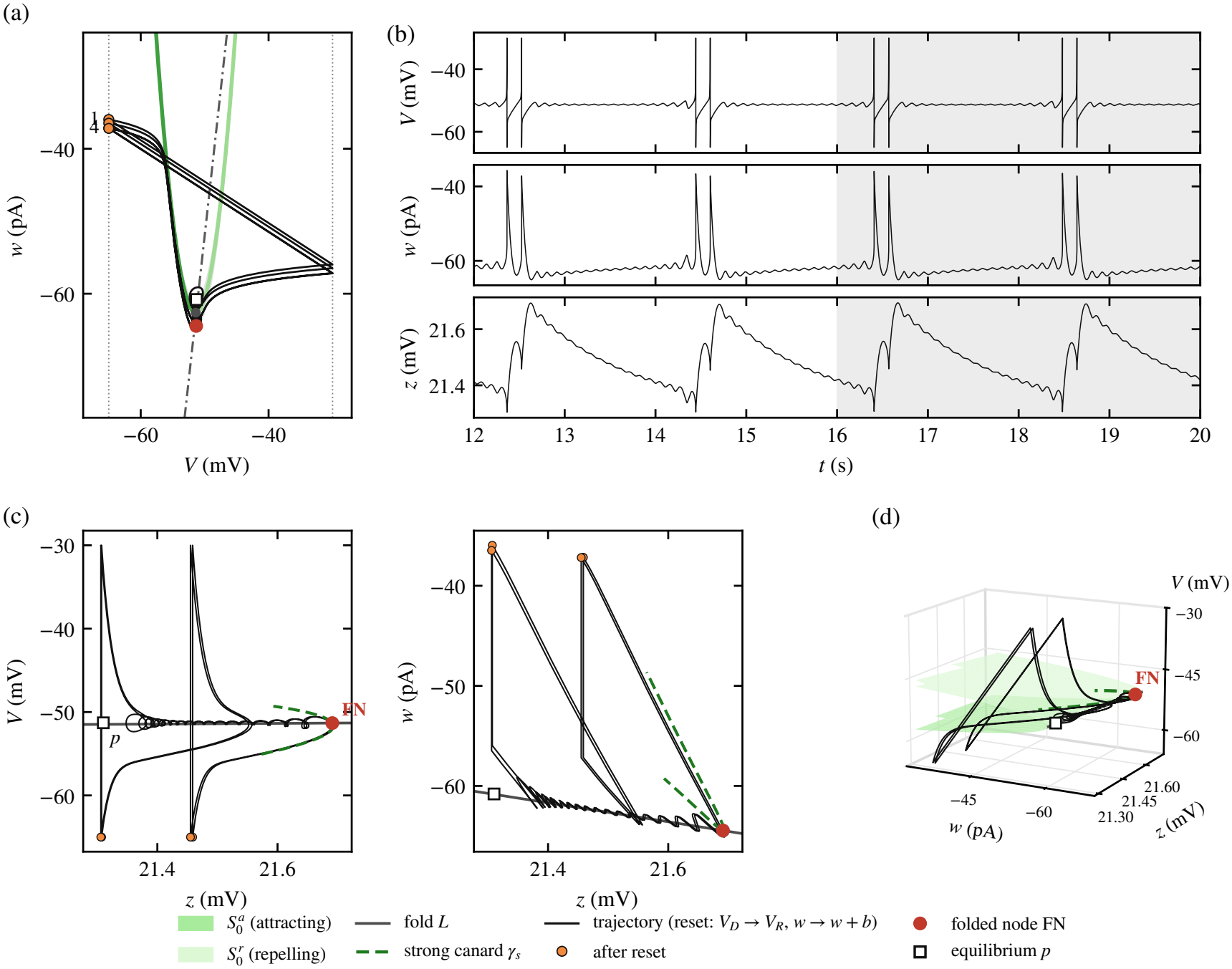
Paired spikes. Same layout and conventions as Fig. 2. Window 16-20 s, over which *z* varies between 21.31 and 21.69 mV. Panel (b) shows the last 8 s of the simulation. The two spikes of a pair are about 160 ms apart, and pairs recur every 1.8-1.9 s. In (c), the small loops near *V* ≈ −52 mV are the subthreshold oscillations near the folded node FN (*z* = 21.69 mV). *Z*_0_ = −29.98 mV, *V*_*R*_ = −65 mV, *b* = 20 pA, no refractory period.

**Figure 6.**
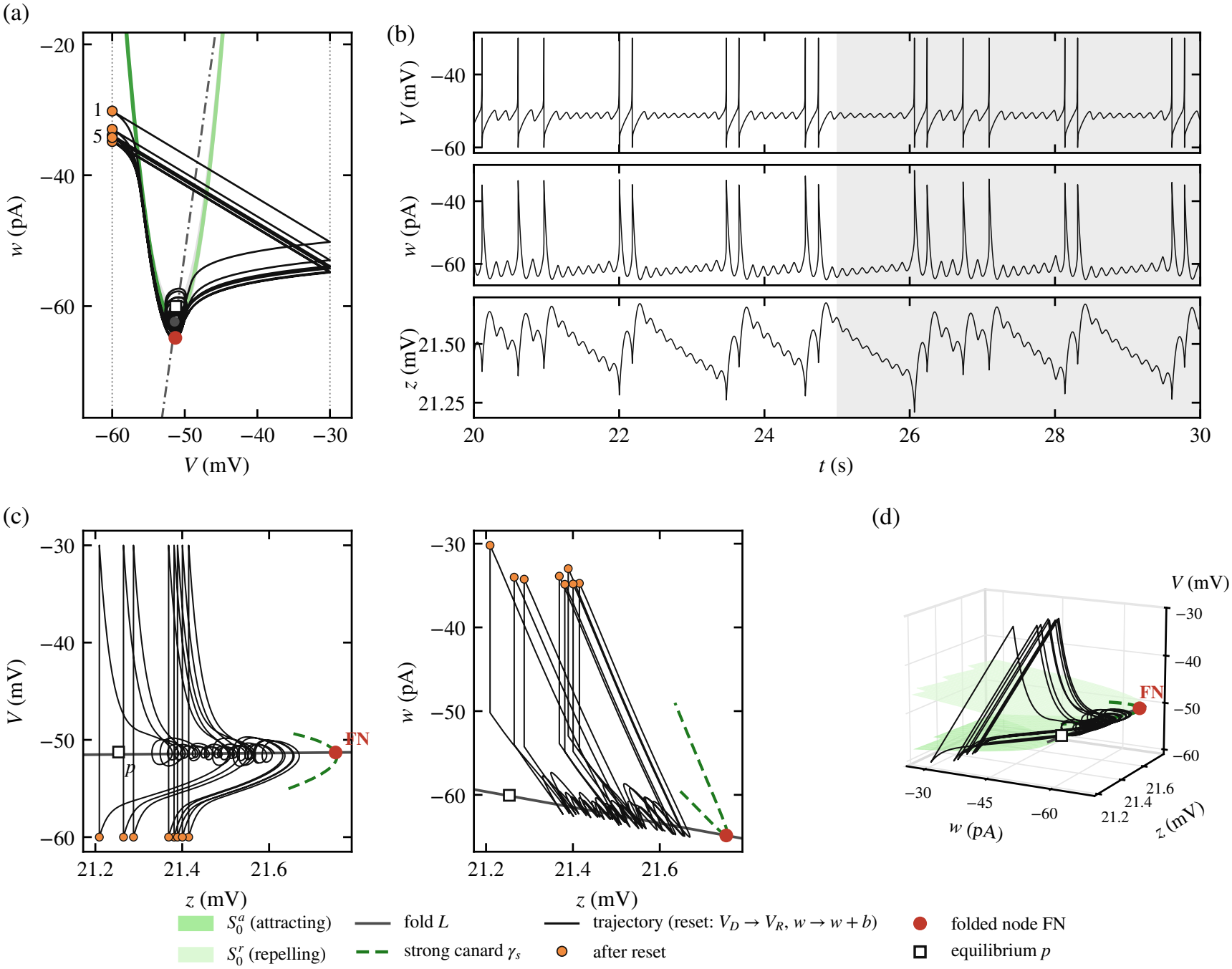
Irregular firing. Same layout and conventions as Fig. 2. Window 25-30 s, over which *z* varies between 21.27 and 21.67 mV. The *z* axes of (c) and (d) extend to the folded node FN (*z* = 21.75 mV). Successive intervals contain different numbers of subthreshold oscillations, and the post-reset values of (*z, w*) do not repeat over the sampled window. *Z*_0_ = −30 mV, *V*_*R*_ = −60 mV, *b* = 20 pA, no refractory period.

**Figure 7.**
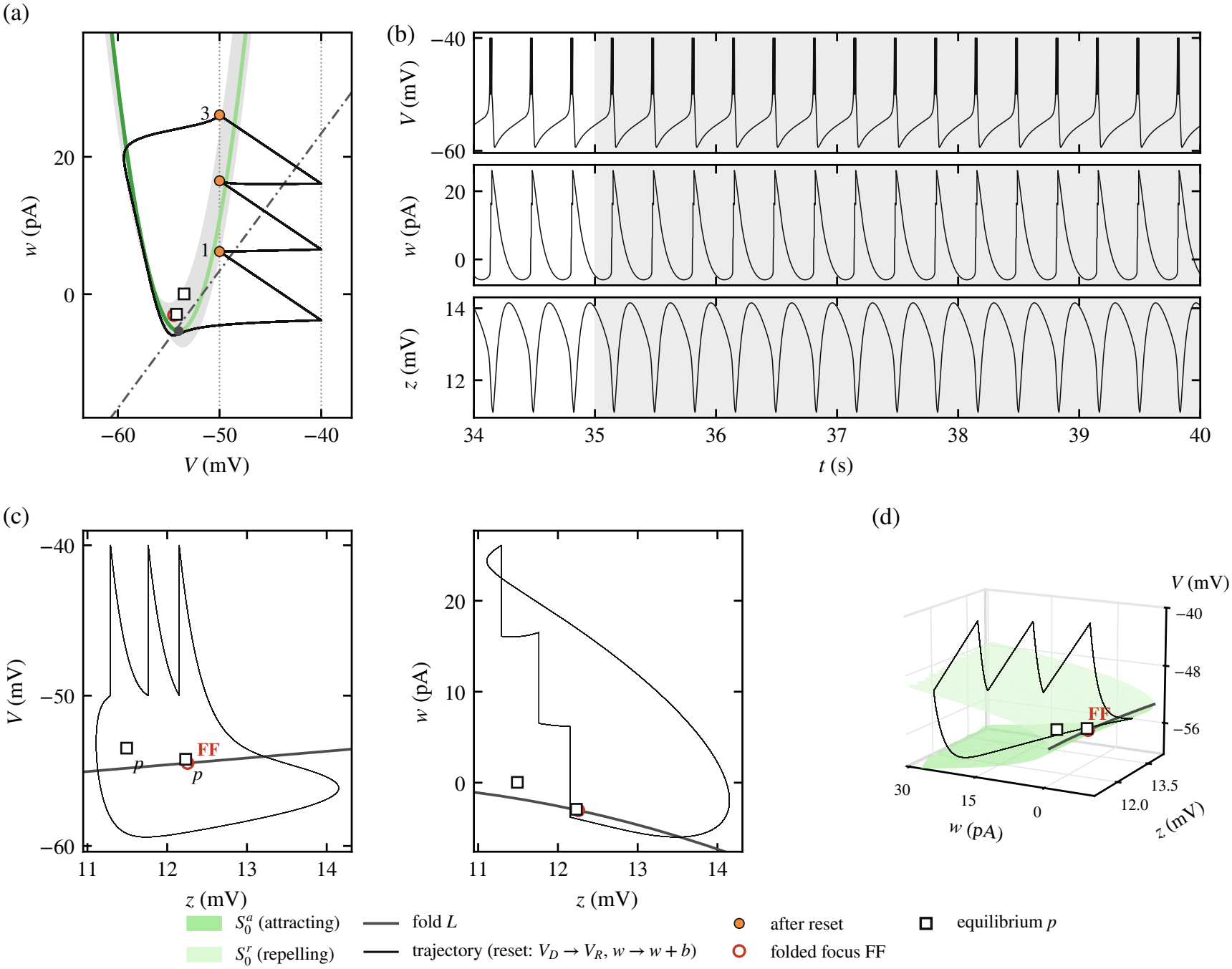
Fast bursting. Same layout and conventions as Fig. 2. Window 35-40 s, over which *z* varies between 11.11 and 14.15 mV. Panel (b) shows the last 6 s of the simulation. At these parameters the fold carries a folded focus FF (open red circle) and a folded saddle outside the plotted range, and the two equilibria (open squares) lie on 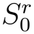. Bursts of three spikes recur every 334 ms. *V*_*R*_ = −50 mV, *b* = 10 pA, *ε* = 0.01 ms^−1^, no refractory period.

Sustained ictal-like firing (Fig. 8) is usually attributed to recurrent excitation in networks [72, 73]. In the iaQIF, it arises in a single neuron. *z* triggers it, and the bistability of the (*V, w*) subsystem maintains it. In the bursting set, rest and bursting coexist over a sampled range of *Z*_0_ roughly between −48.5 and −46.3 mV. The lower Hopf of the equilibrium is subcritical at −46.314 mV; downward continuation by simulation shows persistent firing through −48.5 mV followed by rest at −49 mV. The upper Hopf of the ordinary equilibrium occurs at −41.809 mV. These local bifurcations and finite-time coexistence observations provide candidate mechanisms for transitions. Neither a fold of hybrid periodic orbits nor an offset occurring precisely at a Hopf point can be inferred from parameter sweeps alone: a stable firing branch does not generically terminate as a stable small-amplitude oscillation at a subcritical Hopf. Continuation and stability analysis of the hybrid periodic orbits are needed to classify onset and offset within the dynamical framework of [74]. Noise in this range should produce switching between rest and bursting, as in the excitable rotator with slow feedback [75], where the feedback is positive and there are no small oscillations. Compared with Hodgkin-Huxley models of ion dynamics [2,4], the iaQIF retains the effects of slow ionic changes in a computationally efficient form suitable for large-scale network simulations.

In the irregular set, the small oscillations have a period of about 138 ms (7.2 Hz), close to the period obtained from the complex eigenvalues of the saddle-focus equilibrium near the fold (135 ms). Subthreshold oscillations in this range control spike timing in inferior olive and cortical neurons [76, 77].

**Figure 8.**
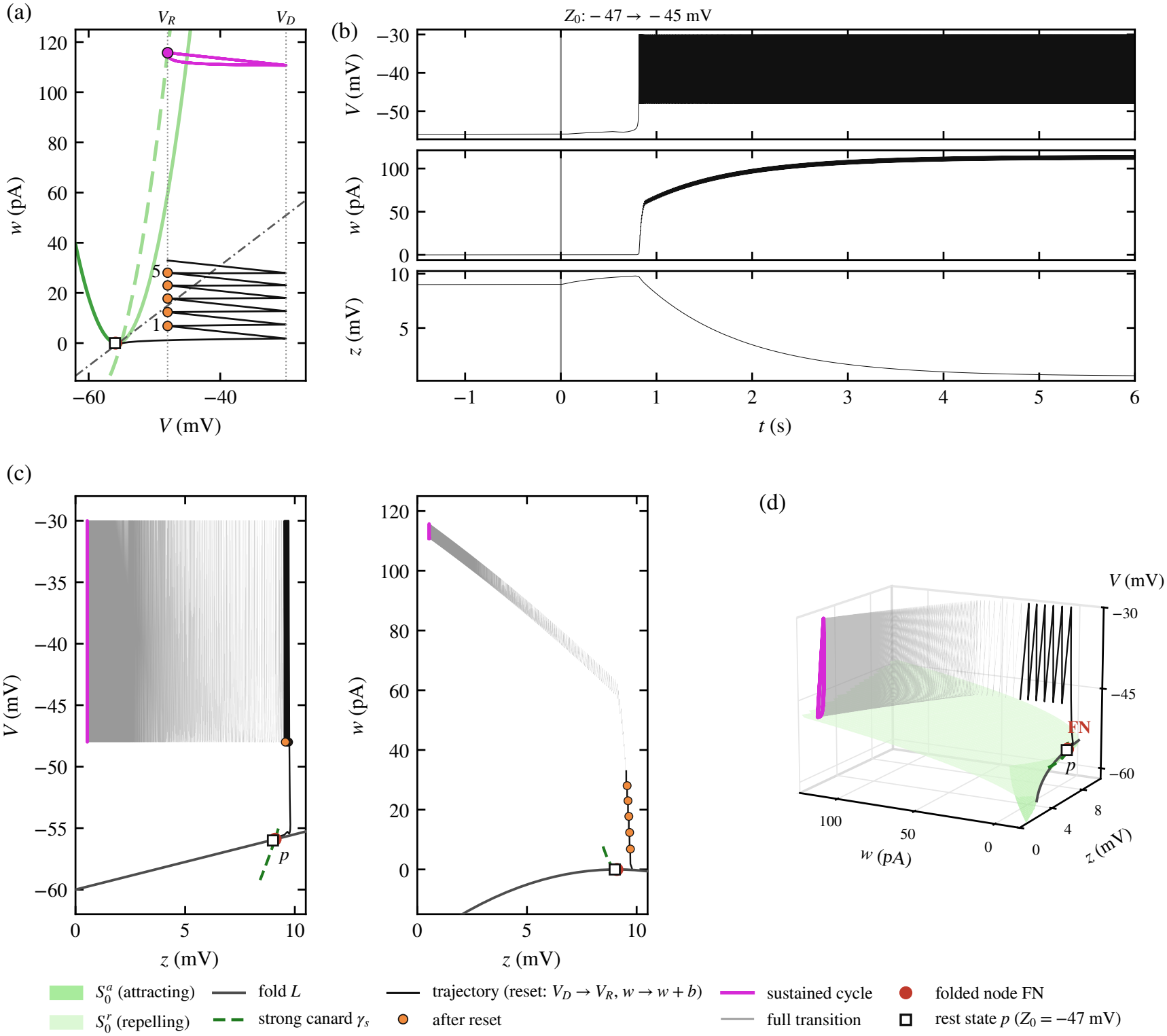
Sustained ictal-like spiking. Same conventions as Fig. 2. The neuron rests at *Z*_0_ = −47 mV (open square *p, V* = −56.0 mV, *z* = 9.0 mV), close to the folded node FN (*z* = 9.10 mV). At *t* = 0, *Z*_0_ is set to −45 mV, beyond the subcritical Hopf bifurcation of the rest state (*Z*_0_ =− 46.31 mV), and the first spike occurs 0.82 s later. (a) Phase plane. Orange dots are the first five resets (numbered). The magenta curve and dot show the sustained cycle and its reset point. The *V* -nullcline is drawn for *z* at onset (solid) and during sustained firing (long dashes). (b) Time courses of *V* , *w* and *z*. The vertical grey line marks the change of *Z*_0_. (c) Projections of the whole trajectory (0-20 s) onto (*z, V* ) and (*z, w*). Grey, full transition. Black, first five spikes. Magenta, sustained cycle. (d) Same trajectory in (*w, z, V* ) with the critical manifold. In the sustained state, *z* = 0.54 mV, *w* after reset is 115.7 pA and the interspike interval is 6.64 ms. *V*_*R*_ = −48 mV, *b* = 5 pA.

**Figure 9.**
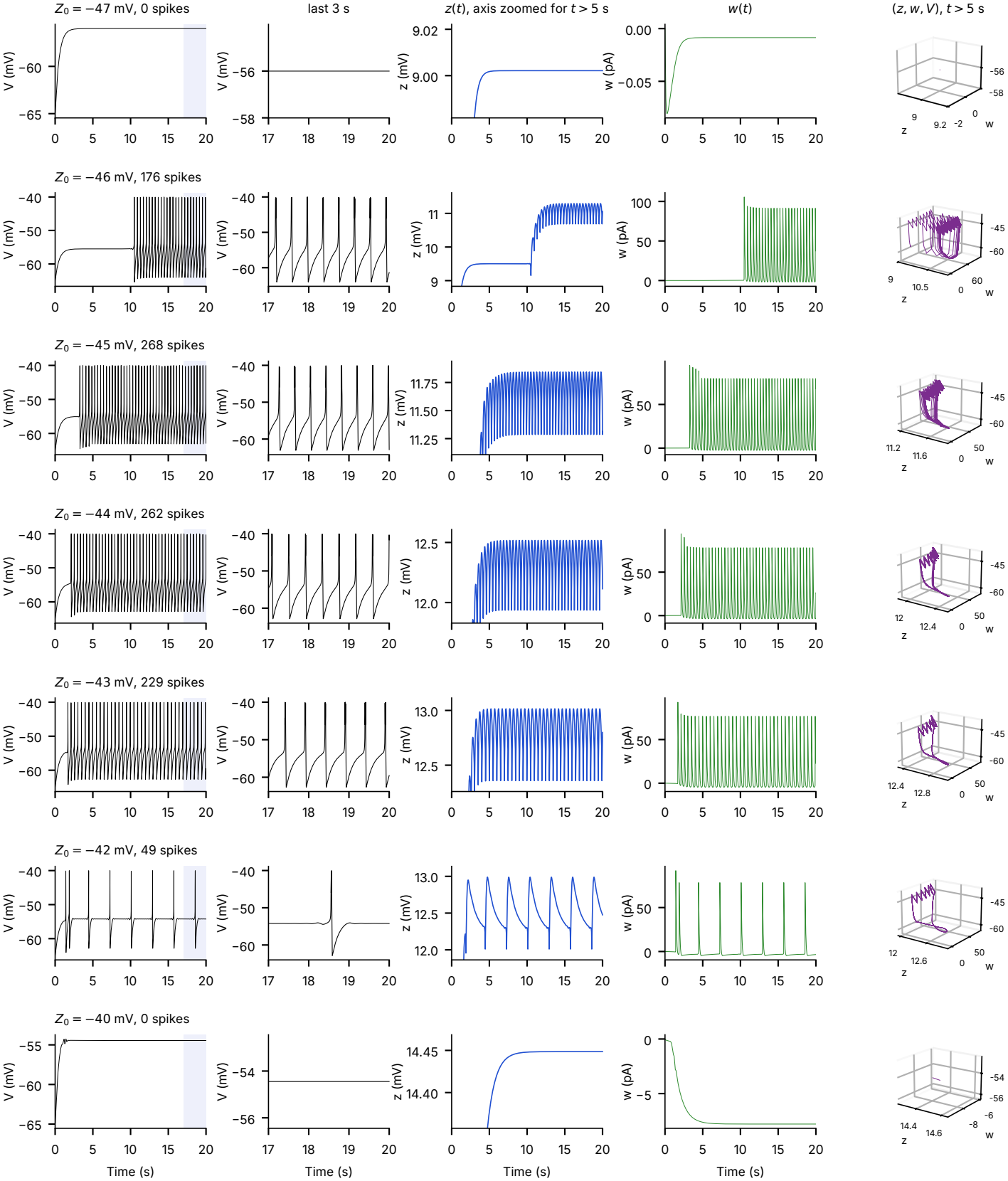
Effect of Z_0_ in the bursting set. Each row corresponds to one value of *Z*_0_, with the total number of spikes over 20 s. From left to right, membrane potential *V* (*t*) over the whole simulation, enlargement of the last 3 s (shaded on the full trace), ionic variable *z*(*t*) with the vertical axis restricted to the values taken after 5 s, adaptation current *w*(*t*), and trajectory in the (*z, w, V* ) space after 5 s. As *Z*_0_ increases, the neuron goes from rest (− 47 mV) to sustained bursting (− 46 to −43 mV), then to bursts separated by subthreshold oscillations (− 42 mV), and back to rest (− 40 mV). At −46 mV, firing starts only after about 10 s, once *z* has risen enough. At −47 mV the neuron stays at rest from this initial condition, but simulations with distinct initial conditions suggest coexistence of bursting and rest over part of this range. The numerical interval [ −48.5, −46.3] mV is not a continuation result for hybrid periodic orbits. *V*_*R*_ = −46 mV, *b* = 14 pA, other parameters as in Table 1. No refractory period, RK4 with Δ*t* = 0.005 ms, initial conditions *V* = *E*_*L*_, *w* = 0, *z* = 0.

**Figure 10.**
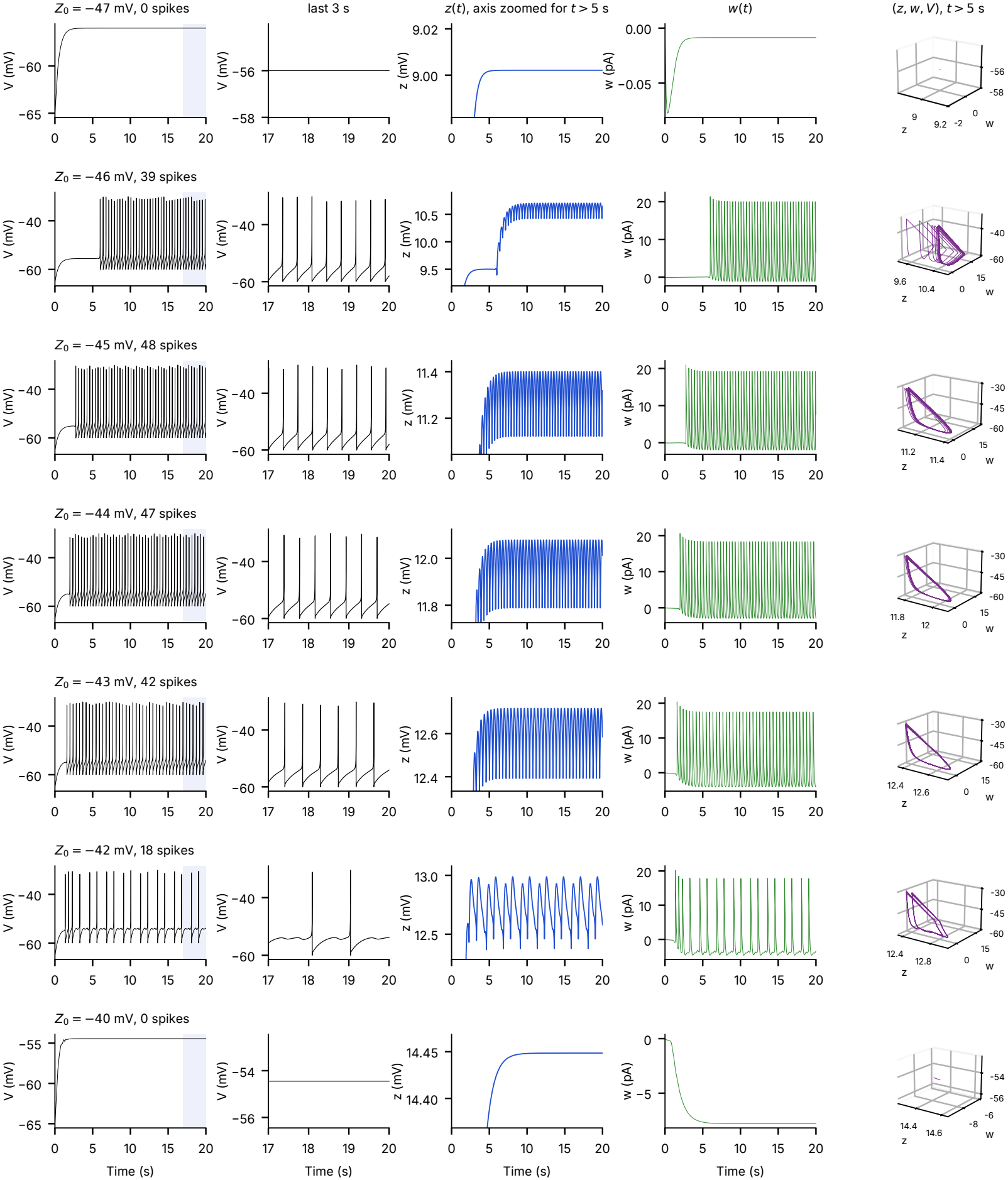
Effect of Z_0_ with a lower reset, a higher spike cutoff and slower adaptation. Same layout as Fig. 9, with *V*_*R*_ = −60 mV, *V*_*D*_ = −30 mV and *τ*_*w*_ = 150 ms. The reset now lies below the fold *V*_*L*_, on the attracting side of the fold; for the trajectories shown, the post-reset state returns towards the attracting sheet and no burst forms. The reset position alone does not guarantee such a return. The neuron fires single spikes instead of bursts. Slower adaptation lowers the firing rate. At *Z*_0_ = −42 mV, single spikes are separated by subthreshold oscillations.

**Figure 11.**
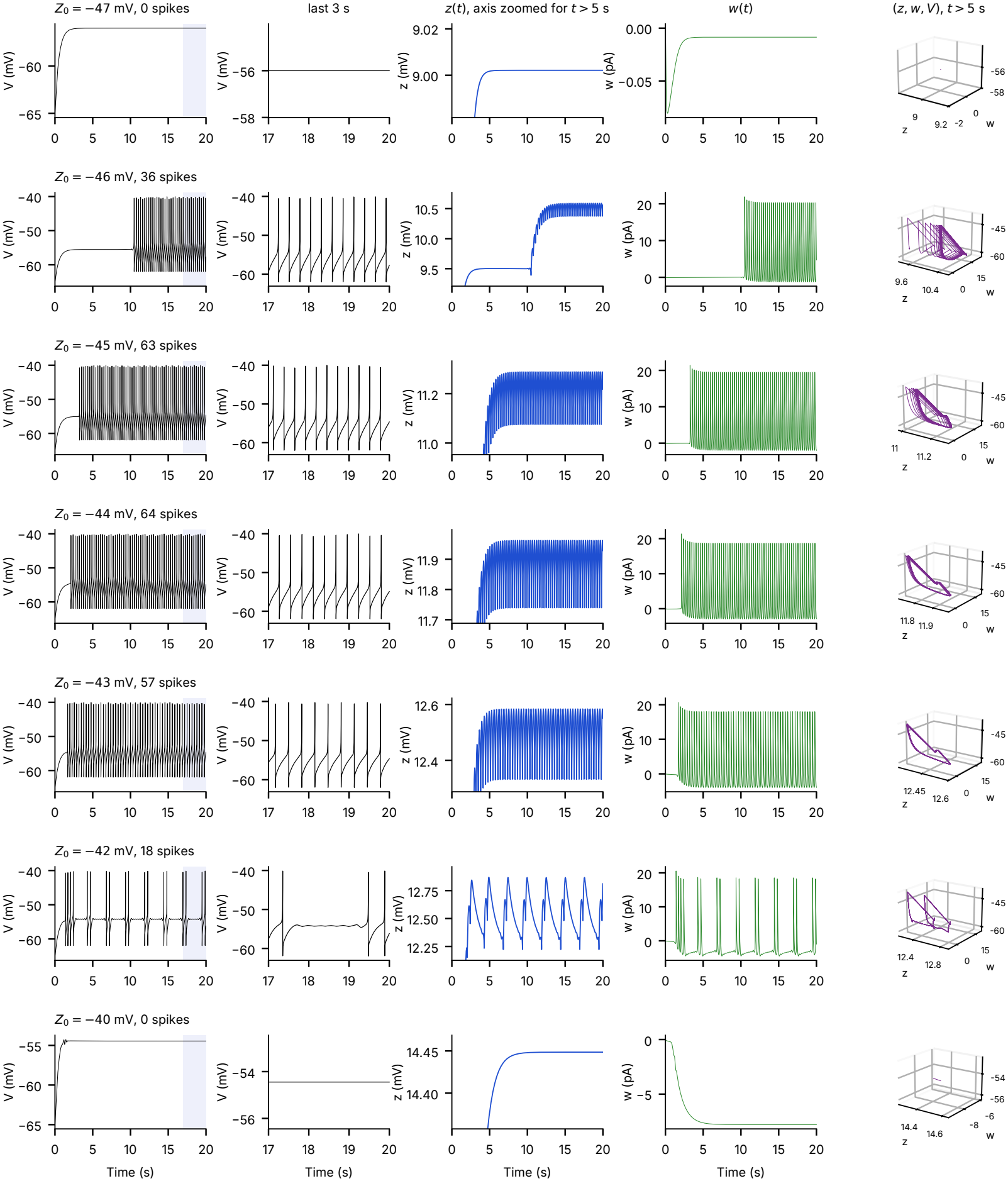
Effect of Z_0_ with a lower reset. Same layout as Fig. 9, with *V*_*R*_ = −62 mV and *b* = 20 pA. As in Fig. 10, the reset lies below the fold, and in the simulations shown single spikes replace bursts. The sequence of regimes as *Z*_0_ varies is otherwise unchanged.

**Figure 12.**
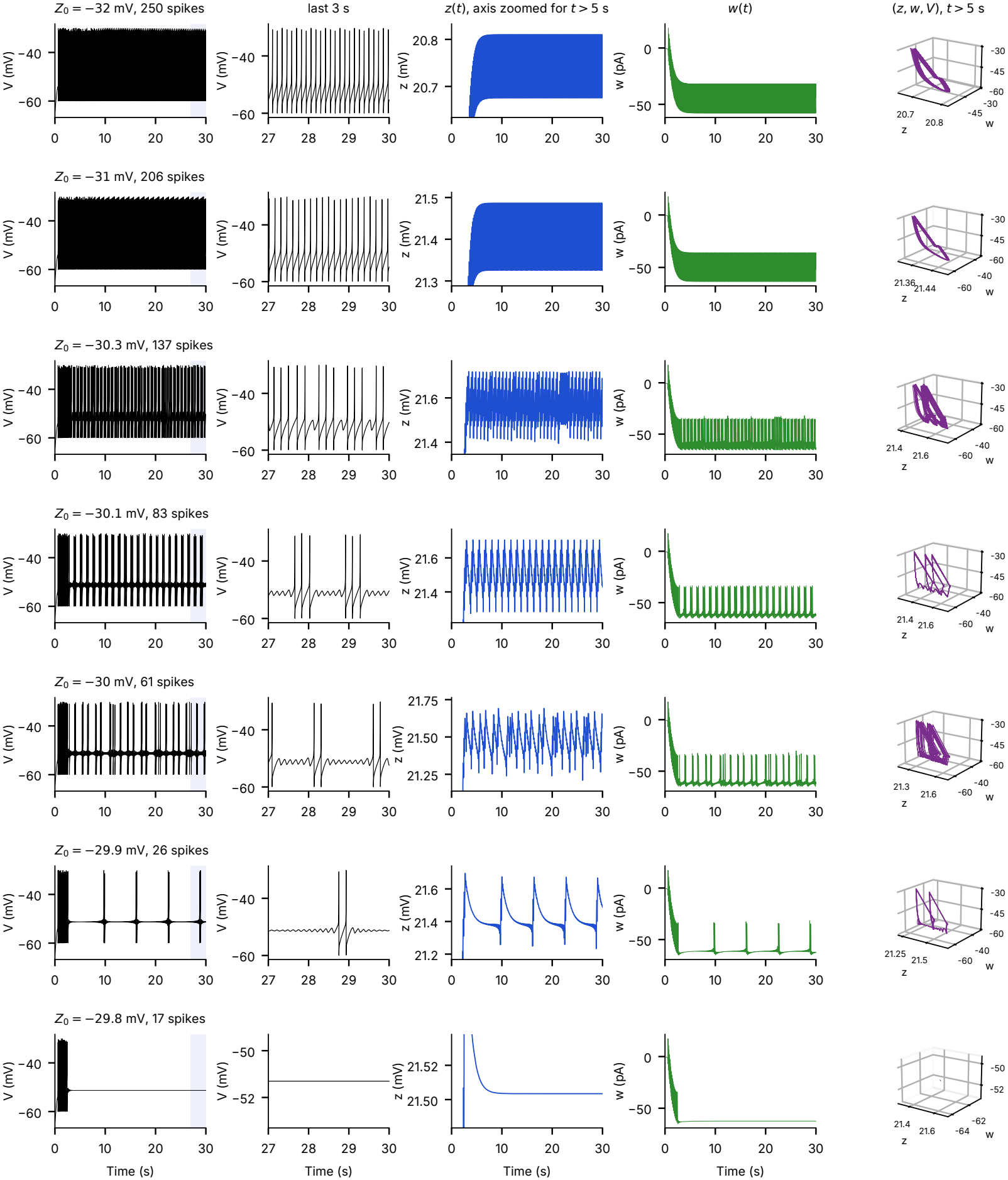
Effect of Z_0_ in the irregular set. Same layout as Fig. 9, over 30 s. As *Z*_0_ increases, the neuron goes from tonic firing (−32 and −31 mV) to mixed-mode oscillations with few subthreshold oscillations (−30.3 mV), regular pairs of spikes separated by subthreshold oscillations (−30.1 mV), irregular firing (−30 mV), rare pairs separated by many subthreshold oscillations (−29.9 mV), and rest after the transient (−29.8 mV). Parameters as in Table 1 (irregular set).

**Figure 13.**
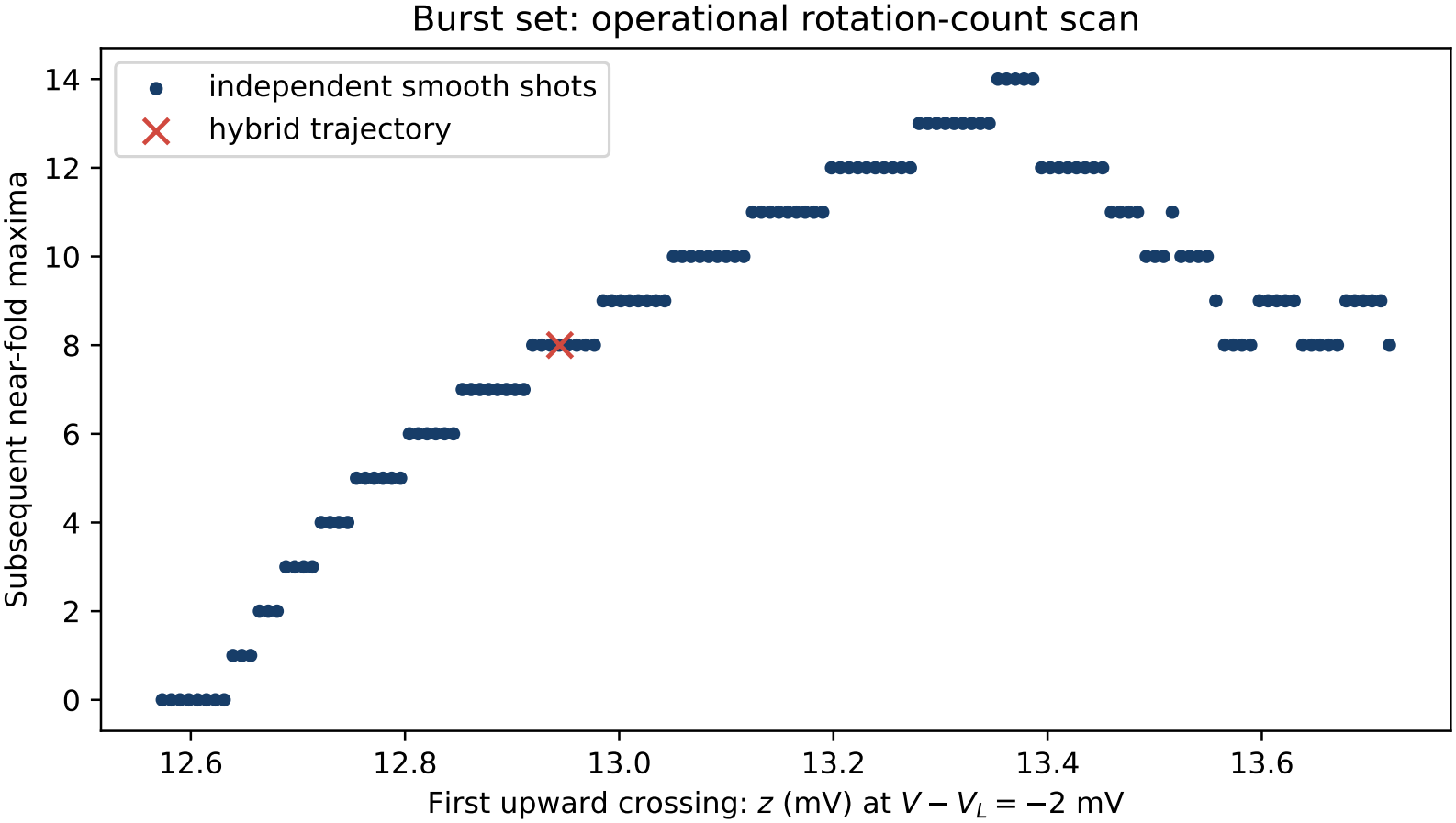
Operational count of near-fold maxima for the smooth shots in the burst set (blue) and actual post-burst section crossings of the hybrid trajectory (red crosses). The latter give eight rotations, consistent with the nearby numerical shooting result. The count jumps are not identified with secondary maximal canards without a finite-*η* manifold computation.

Several mathematical and modelling limitations remain. The reference time-scale ratios are *η* = 0.012–0.03 and *ν* = 0.1–1 (0.1–0.25 for the MMO examples). Because the system operates close to an FSN II, classical folded-node asymptotics alone cannot fully characterize the finite-parameter rotation sectors. Their operational boundaries were estimated numerically. Further work will require independent continuation of slow-manifold intersections, saddle-focus invariant manifolds and hybrid periodic-orbit branches to distinguish the mechanisms involved. The role of the reset was also investigated numerically and would benefit from further mathematical analysis.

The model also does not reproduce all dynamical features observed in experimental recordings. In particular, none of the regimes explored exhibits depolarization block, which has been reported in a QIF model with potassium dynamics [36]. Furthermore, the model parameters were not fitted to experimental recordings, and their physiological relevance remains to be assessed.

Finally, because the voltage equation remains quadratic in *V* for fixed *z*, the iaQIF provides a route towards an exact mean-field reduction, as established for QIF networks [15]. Such a reduction is not available for the AdEx model. It would, however, require an infinite threshold and reset, while adaptation would need to be treated using an additional approximation [51]. A mean-field iaQIF could therefore provide a useful building block for incorporating ionic dynamics into large-scale models of epileptic foci [78].

Overall, the iaQIF provides a tractable framework for investigating how slow ionic dynamics and adaptation interact to shape neuronal excitability across multiple timescales.

## 5 Acknowledgments

The project leading to this publication has received funding from the Excellence Initiative of Aix-Marseille Université - AMidex, a French “Investissements d’Avenir programme” AMX-21-IET-017.

## Supporting Information

### Parameter sweep

### Smooth bifurcation geometry

We evaluated equilibria and the cubic characteristic polynomial in dimensionless coordinates. For the Hopf points listed below, the third eigenvalue is negative, the complex-conjugate pair crosses the imaginary axis transversely when *Z*_0_ is varied, and the first Lyapunov coefficient is positive (subcritical Hopf, in the normal-form convention of [61]). The absolute value of the coefficient depends on eigenvector and time normalization. In Table 6 we report its sign only. This criticality pertains to the smooth system, not to the stability or continuation of reset-induced periodic orbits.

### Rotation counts

The independent integrations use the exact nondimensionalized vector field, a Runge–Kutta scheme with event location at the spike threshold, and the stated reset without a refractory period. For the burst set, smooth trajectories are launched at *V* = *V*_*L*_(*z*) − 6 mV, *w* = *h*(*V, z*), on a grid of 141 initial *z* values between 12 and 13.4 mV. On their first upward crossing of Σ, we record the entrance coordinates and count subsequent voltage maxima within 3 mV of the fold before the first spike. No artificial reset or projection is used for these smooth shots. The independent hybrid trajectory (starting from *V* = *E*_*L*_, *w* = *z* = 0) provides a comparison. This sampling probes only a one-dimensional curve of entry points in the section, not the whole two-dimensional section or the intersections of the finite-*η* slow manifolds.

